# RNA Hexamer Motifs Promote RNA-Binding Protein-Mediated Nuclear Shuttling of Oligonucleotide Therapeutics

**DOI:** 10.64898/2026.12.09.772657

**Authors:** Rong Chang, Yao Li, Yang Fang, Ke Zhang

## Abstract

Efficient nuclear delivery remains a key challenge for oligonucleotide therapeutics targeting nuclear RNA. Inspired by naturally occurring RNA localization mechanisms, we developed RNA hexamer motifs that recruit endogenous nucleocytoplasmic shuttling RNA-binding proteins (RBPs) to promote nuclear accumulation. Using hnRNPA1 as a model RBP, we identified a high-affinity RNA hexamer, R1, and generated chemically optimized derivatives. RBP profiling and functional perturbation studies implicated hnRNPA1 and hnRNPA2B1 in R1-mediated nuclear accumulation, while transcriptome-wide analyses revealed limited perturbations in gene expression and alternative splicing. Motif incorporation enhanced antisense oligonucleotide- and small interfering RNA-mediated modulation of nuclear RNA targets *in vitro* and *in vivo*. Integration of R1 with a bottlebrush polymer-assisted delivery platform increased exon 53 skipping approximately threefold across muscle tissues in a mouse model of Duchenne muscular dystrophy relative to the corresponding R1-free formulation. These findings establish RNA-based nuclear targeting as a modular delivery strategy, extending the sequence programmability of oligonucleotide therapeutics from molecular target recognition to subcellular localization.

---

Nuclear RNA is increasingly recognized as a clinically actionable pharmacological target^1,2^. Nusinersen modifies SMN2 pre-mRNA splicing^3^, approved exon-skipping drugs for *Duchenne muscular dystrophy* (*DMD*)^4–10^ act on dystrophin pre-mRNA, and emerging therapeutics such as del-desiran target pathological nuclear-retained RNAs in myotonic dystrophy type 1 (DM1)^11,12^. Despite their distinct mechanisms and chemistries, these therapies share a common requirement: sufficient intact oligonucleotide must reach the nucleus to engage its RNA target. Following cellular uptake, oligonucleotides are predominantly trafficked through the endosomal pathway, where inefficient release limits intracellular delivery^13–17^. Considerable efforts have therefore focused on promoting endosomal escape using cationic polymers^18,19^ and peptides^20–22^, amphiphilic or hydrophobic species^23–25^, ionizable lipids^26,27^, and small-molecule endosomolytic agents^28–31^. However, endosomal escape remains inefficient in many delivery systems, and approaches involving membrane destabilization may disrupt endosomal function and introduce toxicity^32,33^. Moreover, productive endosomal release does not necessarily ensure sufficient nuclear accumulation. Thus, directing intracellularly available oligonucleotides toward the nucleus represents a distinct and complementary opportunity to improve productive delivery^34^.

One avenue for directing intracellular oligonucleotide trafficking is to harness endogenous protein-mediated nuclear transport pathways. Classical nuclear localization signals (NLSs) recruit the importin-α/importin-β machinery^35,36^ and have been conjugated to proteins^37^, nucleic acids^38,39^, and nanoparticles^40,41^ to promote nuclear accumulation. However, electrostatic interactions between their cationic residues^35^ and polyanionic oligonucleotide cargoes can compromise NLS accessibility for importin recognition^42,43^, although promising results have been demonstrated with charge-neutral phosphorodiamidate morpholino oligomers (PMOs)^44,45^. Beyond peptide signals, small-molecule ligands, including benzyl boronate tags^46^ and BET-binding compounds^47^, have also been used to engage endogenous proteins and promote nuclear accumulation of oligonucleotides. More broadly, oligonucleotide chemistry itself can influence protein-mediated trafficking. Phosphorothioate (PS) modifications promote extensive interactions with plasma, cell-surface, and intracellular proteins, which contribute to the uptake and nuclear accumulation of PS oligonucleotides^48,49^. However, interactions with unintended protein partners can also contribute to liabilities associated with systemically administered PS antisense oligonucleotides (ASOs)^13,50^. Collectively, these studies establish endogenous protein recruitment as a promising basis for nuclear delivery^3,51–54^ and raise the possibility of exploiting nucleotide sequences themselves to encode interactions with nuclear trafficking proteins.

Of particular interest are RNA-binding proteins (RBPs) that couple RNA recognition^55,56^ with nucleocytoplasmic shuttling activity^57,58^. We hypothesize that a compact RNA motif could serve as a programmable recognition element to recruit nuclear shuttling RBPs and promote the nuclear accumulation of associated oligonucleotides (Fig. 1a). This approach could introduce nuclear-targeting functionality through an appended RNA sequence, which allows a compact element to supply the nucleus-homing function through a defined interaction.

**Figure 1:**
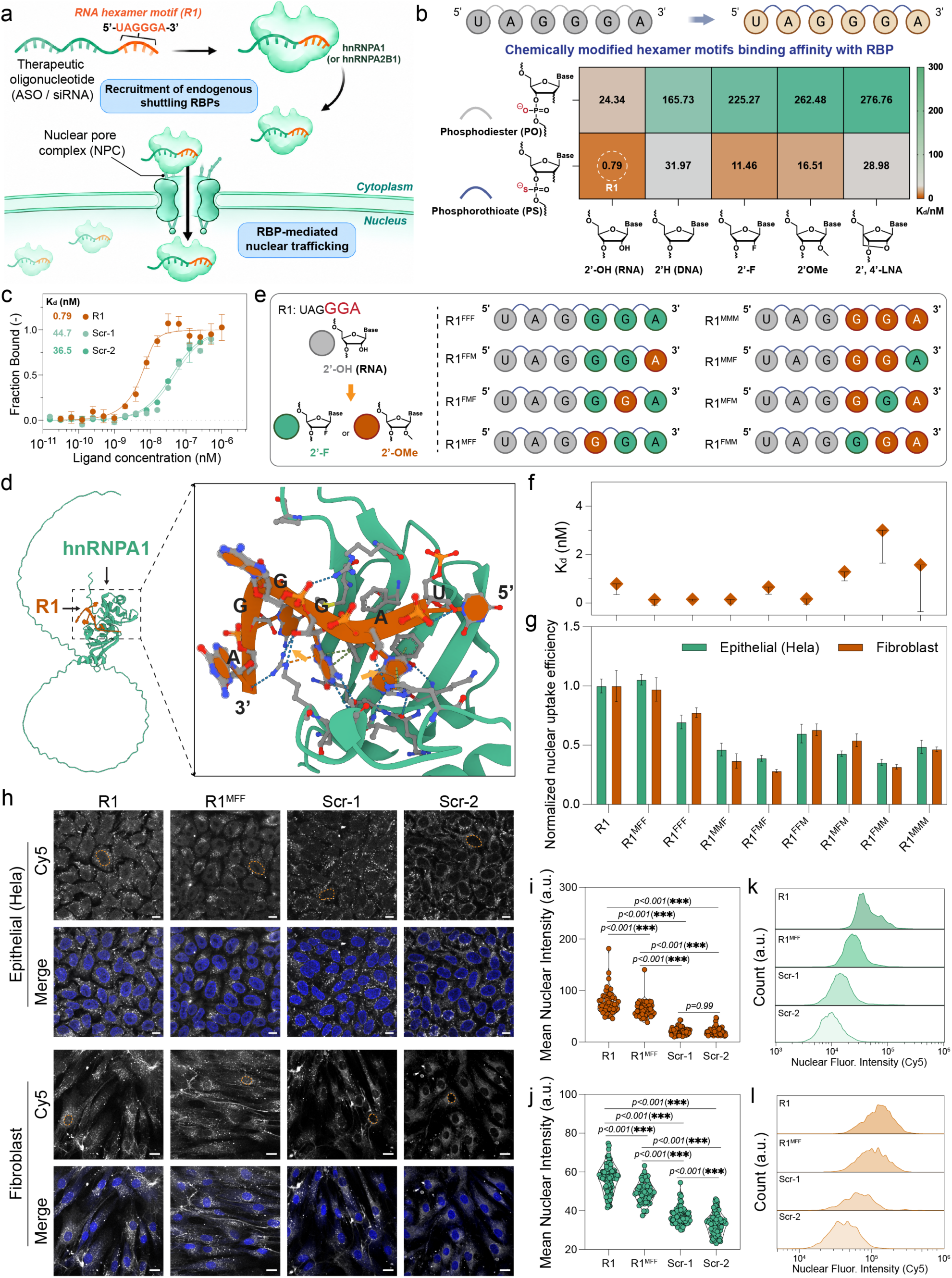
Engineering RNA hexamer motifs for hnRNPA1-mediated nuclear import. **a,** Schematic illustration of proposed RBP-hitchhiking mechanism for nuclear shuttling. **b,c,** hnRNPA1 binding analysis of chemically modified (**b**) and scrambled R1 variants (**c**) (n = 3 replicates per group), demonstrating the contribution of backbone chemistry and sequence specificity to molecular recognition. **d,** Structural model of the hnRNPA1–R1 complex based on AlphaFold3^62^, highlighting predicted hydrogen-bonding interactions involving the 5′-UAG region of R1. **e,** Design of position-selectively modified R1 variants bearing 2′-F or 2′-OMe substitutions in the 3′-GGA region. **f,g,** Dissociation constants (K_d_) of hnRNPA1 binding (**f**) and normalized nuclear uptake efficiency values (**g**) of eight position-selectively modified R1 variants (n = 3 replicates per group). **h–l,** Fluorescence imaging (**h**, mean nuclear intensity quantified in **i** and **j**) and isolated-nucleus flow cytometry analysis histograms (**k** and **l**) showing enhanced nuclear accumulation of selected RNA hexamer motifs, including R1 and R1^MFF^, in epithelial (HeLa) and human DM1 patient-derived fibroblasts. Scale bars, 10 μm (**h**). Data are presented as mean ± s.d., except for the K_d_ data in panel **b,f**, which represent the global fit of three independent experiments with the confidence error bars derived from the multi-target fit. P values were determined by one-way ANOVA followed by Tukey’s post hoc test. *P < 0.05, **P < 0.01, ***P < 0.001. For **i,j**, n = 50–100 cells from three independent biological replicates per group.

To test this strategy, we identified and chemically optimized an RNA hexamer motif, termed R1, that retains RBP recognition after cargo conjugation and enhances nuclear accumulation and functional activity against nuclear RNA targets. Mechanistic studies implicate hnRNPA1 and hnRNPA2B1 in R1-dependent nuclear accumulation. The applicability of this approach extends to both ASOs and interfering RNAs, with enhanced pharmacological activity against nuclear RNA targets demonstrated i*n vitro* and *in vivo*. We further demonstrate compatibility with a pharmacokinetics-modifying bottlebrush polymer platform for systemic delivery, achieving enhanced exon 53 skipping across muscle tissues in a murine *Dmd* model. Together, these findings establish RNA-encoded recruitment of endogenous trafficking proteins as a modular strategy to promote nuclear delivery, extending the sequence programmability of oligonucleotide therapeutics from molecular target recognition to subcellular localization.

## R1 variants exhibit high-affinity hnRNPA1 binding and enhance nuclear trafficking

Heterogeneous nuclear ribonucleoprotein A1 (hnRNPA1) is a prototypical shuttling RBP^57,59^. It contains two RNA recognition motifs (RRMs) and a C-terminal M9 nucleocytoplasmic shuttling signal recognized by the β-karyopherins Transportin-1 and Transportin-2 (TNPO1/2), which mediate its nuclear import^60,61^. hnRNPA1 also recognizes the high-affinity RNA motif, 5′-UAGGGA-3′, originally identified by SELEX and subsequently characterized through quantitative affinity profiling of its UP1 (RRM1-RRM2) domain^59^. This motif therefore provides a sequence-defined recognition element for engaging the endogenous hnRNPA1 nuclear shuttling pathway^59^.

The unmodified RNA motif binds hnRNPA1 with a dissociation constant (K_d_) of 24.3 nM. To strengthen hnRNPA1 recruitment in the presence of competition from endogenous RNAs, we systematically evaluated sugar modifications, including 2′-deoxy (DNA), 2′-fluoro (2′-F), 2′-O-methyl (2′-OMe), and locked nucleic acid (LNA) substitutions, as well as the replacement of phosphodiester (PO) linkages with phosphorothioate (PS) linkages (Fig. 1b). While DNA and 2′ modifications generally reduced binding affinity to hnRNPA1, PS-modified constructs consistently exhibited higher affinity than the corresponding PO variants (Fig. 1b and Extended Data Fig. 1a). Among the variants tested, the PS-modified motif (termed R1) displayed the highest affinity (K_d_ = 0.79 nM), while two sequence-scrambled PS variants (Scr-1 and Scr-2) exhibited substantially reduced binding affinities (K_d_ = 44.7 nM and 36.5 nM, respectively), supporting sequence-dependent binding (Fig. 1c). The PS-modified variant (R1) was therefore selected as the lead for further optimization.

Structural modeling using AlphaFold3^62^ yielded a high-confidence model of the complex, which predicted that the 2′-OH groups of the three 5′-terminal nucleotides of R1 contribute prominently to hnRNPA1 recognition (Fig. 1d), whereas those of the three 3′ nucleotides make limited contributions. Guided by this structural hypothesis, we introduced 2′-F and 2′-OMe substitutions at the three 3′ nucleotides and screened all possible combinations of these modifications for human hnRNPA1 binding and nuclear uptake efficiency (Fig. 1e). All eight structures retained high binding affinity, with Kd values of approximately 3 nM or lower, indicating that these modifications exerted minimal effects on molecular recognition (Fig. 1f and Extended Data Fig. 1b). Importantly, the variant, R1^MFF^, exhibited 140 pM binding affinity to hnRNPA1. Further, we screened the modified motifs using flow cytometry of isolated nuclei. Relative nuclear accumulation, defined as the ratio of nuclear to whole-cell fluorescence (Extended Data Fig. 1c), was comparable between R1 and R1^MFF^ in epithelial cells and fibroblasts (Fig. 1g). Further characterization demonstrated that both motifs enhanced nuclear accumulation in these cell types, as assessed by fluorescence imaging (Fig. 1h), quantitative image analysis (Fig. 1i,j and Extended Data Fig. 1d,e), and isolated-nucleus flow cytometry (Fig. 1k,l and Extended Data Fig. 1f,g). These findings support R1 and R1^MFF^ as compact, chemically tunable motifs for promoting nuclear accumulation, and both motifs were selected for subsequent studies.

## hnRNPA1 and hnRNPA2B1 are mediators of R1-directed nuclear transport

To explore the broader landscape of RBPs potentially involved in R1-mediated nuclear delivery, we assembled a panel of 13 proteins, encompassing hnRNP-family members and other RBPs with reported nucleocytoplasmic shuttling activity. Binding analysis revealed marked differences in R1 affinity across the tested proteins, with the three highest-affinity proteins identified as hnRNPA1 (K_d_ = 0.79 nM), hnRNPA2B1 (K_d_ = 5.8 nM) and FUS (K_d_ = 14 nM) (Fig. 2a). Functional perturbation by siRNA-mediated depletion of hnRNPA1 or hnRNPA2B1 (Extended Data Fig. 2a) reduced nuclear accumulation of both R1 and R1^MFF^ by approximately 33.5%–45.8%, whereas FUS depletion produced minimal effects despite measurable R1 binding (Fig. 2b).

**Figure 2:**
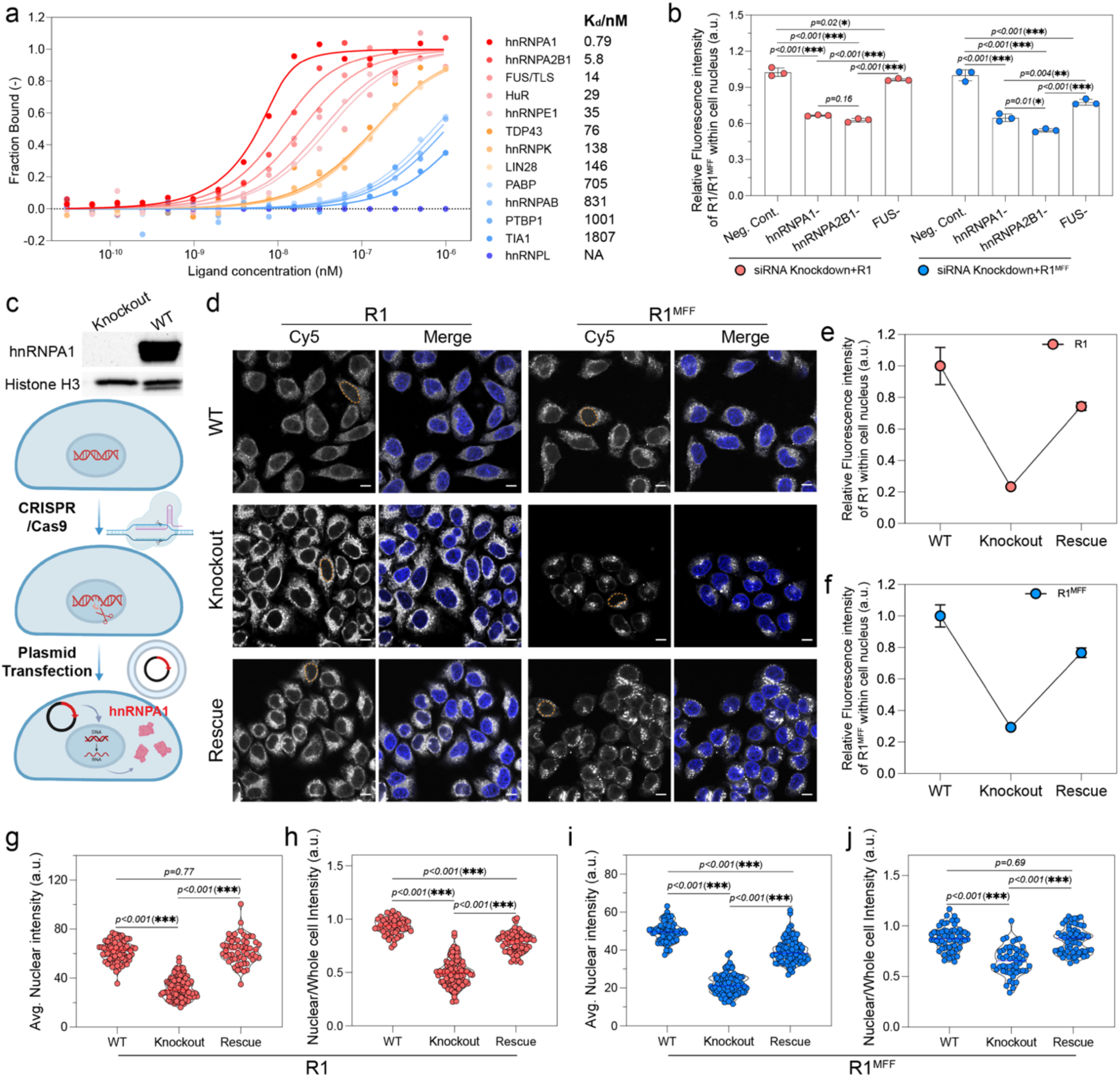
RNA-binding protein-dependent nuclear import of RNA hexamer motifs. **a,** R1 binding affinity curves across a focused panel of 13 RBPs comprising hnRNP-family proteins and nucleocytoplasmic shuttling RBPs for evaluating motif selectivity. The screen identified hnRNPA1, hnRNPA2B1 and FUS as the proteins exhibiting the highest binding affinities (n = 3 replicates per group). **b,** Isolated-nucleus flow cytometry analysis showing reduced R1- and R1^MFF^-mediated nuclear import following siRNA-mediated knockdown of hnRNPA1 or hnRNPA2B1, but not FUS (n = 3 replicates per group). **c,** Western blot validation of hnRNPA1 knockout cells and schematic illustration of the hnRNPA1 knockout-and-rescue experimental design for evaluating hnRNPA1-mediated nuclear uptake**. d–f,** Fluorescence imaging (**d**) and isolated-nucleus flow cytometry analysis of the loss-and-rescue study showing reduced nuclear import of R1 (**e**) and R1^MFF^ (**f**) in hnRNPA1 knockout cells and restoration after hnRNPA1 re-expression. Scale bars (**d**), 10 μm. **g–j**, Image-based quantification of nuclear fluorescence intensity and nuclear-to-whole-cell fluorescence ratios, further supporting hnRNPA1-dependent nuclear import behavior. Data are presented as mean ± s.d.; P values were determined by one-way ANOVA followed by Tukey’s post hoc test. *P < 0.05, **P < 0.01, ***P < 0.001. For **h-k**, n = 50–100 cells from three independent biological replicates per group.

The requirement for hnRNPA1 was further tested genetically. Using CRISPR-Cas9, hnRNPA1-knockout HeLa cells were generated for the loss-of-function and rescue experiments (Fig. 2c and Extended Data Fig. 2b). R1- and R1^MFF^-mediated nuclear accumulation was decreased by approximately 76.7% and 70.7% relative to wild-type cells, respectively (Fig. 2d–f). Re-expression of hnRNPA1 using plasmid transfection restored nuclear trafficking activity approximately 75.5% of the wild-type level,, showing that R1- or R1^MFF^-mediated nuclear transport is dependent on hnRNPA1 expression (Fig. 2e–f). Image-based quantification of mean nuclear fluorescence intensity and nuclear-to-whole-cell fluorescence intensity ratios in R1- or R1^MFF^-treated cells yielded results consistent with isolated-nucleus flow cytometry (Fig. 2g–j). Similar hnRNPA1 dependence was observed when R1 was attached to ASO and siRNA cargos (Extended Data Fig. 2c–h). Collectively, these data establish hnRNPA1 and hnRNPA2B1 as functional mediators of R1-directed nuclear trafficking.

## R1 and R1^MFF^ conjugation enhances ASO- and siRNA-mediated silencing of nuclear *MALAT1*

To determine whether RNA hexamer motif conjugation enhances the activity of oligonucleotide therapeutics against nuclear RNA targets, we evaluated both RNase H-mediated antisense silencing and RNA interference-based gene knockdown pathways. As a representative nuclear target, we used *MALAT1* (metastasis-associated lung adenocarcinoma transcript 1), a predominantly nucleus-retained long noncoding RNA (lncRNA) implicated in gene regulation and cancer metastasis. Validated gapmer ASO^47^ and siRNA^63,64^ sequences targeting *MALAT1* were conjugated with R1 and R1^MFF^ (Fig. 3a). Binding affinity measurements showed no marked loss of hnRNPA1 binding when the ASO and the siRNA were conjugated to R1/R1^MFF^ (Extended Data Fig. 3a–b).

**Figure 3:**
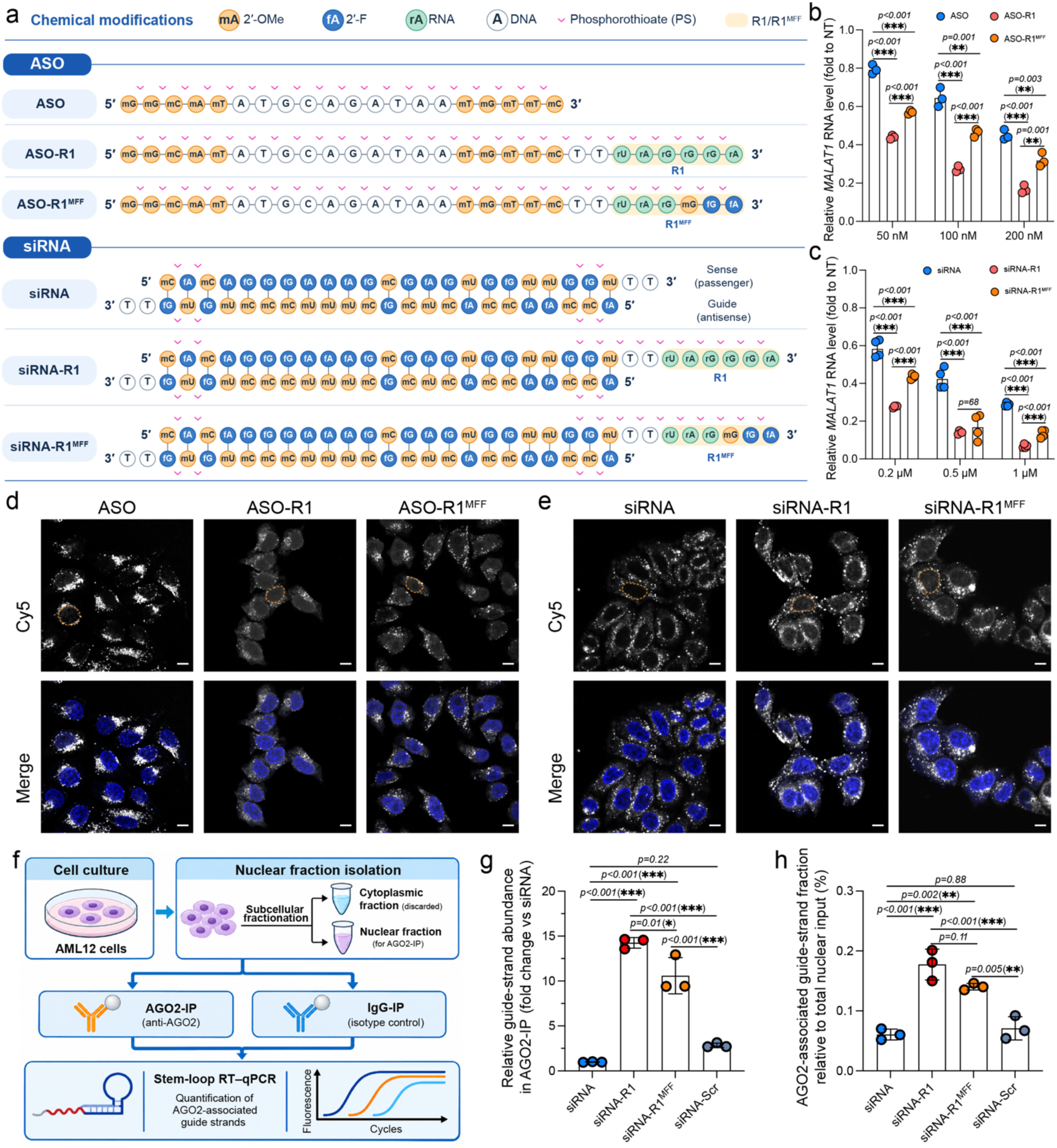
R1 and R1^MFF^ enhance oligonucleotide potency in *MALAT1* knockdown. **a,** Schematic structures of *MALAT1*-targeting ASO- and siRNA-R1/R1^MFF^ hybrids. **b,c,** RT-qPCR analysis of human *MALAT1* knockdown following treatment with unconjugated or motif-conjugated ASO (**b,** n = 3 replicates per group) and siRNA (**c,** n = 4 replicates per group) under transfection-mediated and gymnotic delivery conditions, respectively. **d,e,** Representative fluorescence images showing enhanced nuclear accumulation of motif-conjugated oligonucleotides. Scale bars, 10 μm (**d**,**e**). **f,** Schematic illustration of the nuclear AGO2immunoprecipitation and guide-strand quantification. **g,h,** Quantification of siRNA guide-strand abundance in nuclear AGO2 immunoprecipitates (**g,** n = 3 replicates per group) and AGO2-associated guide fraction relative to total nuclear guides (**h,** n = 3 replicates per group). Data are presented as mean ± s.d.; P values were determined by one-way ANOVA followed by Tukey’s post hoc test for **b,c,g,h**, *P < 0.05, **P < 0.01, ***P < 0.001.

*MALAT1* transcript levels were measured by reverse transcription quantitative polymerase chain reaction (RT-qPCR) 72 h after treatment and normalized to *GAPDH* expression. ASOs were delivered by Lipofectamine-mediated transfection, whereas siRNAs were evaluated under gymnotic conditions; these conditions were selected to provide quantifiable *MALAT1* knockdown for each oligonucleotide class. Both R1- and R1^MFF^-conjugated oligonucleotides exhibited enhanced potency in a dose-dependent manner, with R1 generally outperforming R1^MFF^ (Fig. 3b–c). Notably, under gymnotic conditions, siRNA-R1 reduced residual human *MALAT1* transcript levels to below 9% and achieved comparable knockdown at approximately fivefold lower concentrations than motif-free siRNA, indicating enhanced silencing potency (Fig. 3c). Consistent with improved activity, R1-conjugated oligonucleotides showed enhanced nuclear accumulation, as demonstrated by fluorescence imaging (Fig. 3d–e) and isolated-nucleus flow cytometry (Extended Data Fig. 3c–d).

To determine whether R1-enhanced nuclear accumulation of siRNA was accompanied by increased association of the pharmacologically active guide strand with AGO2, AGO2 was immunoprecipitated from nuclear fractions and the associated guide strand was quantified by stem-loop RT-qPCR (Fig. 3f and Extended Data Fig. 3e-f). R1-conjugated siRNA showed an approximately 14-fold increase in nuclear AGO2-associated guide strand abundance compared with unconjugated siRNA, with a smaller increase (∼10-fold) observed for the R1^MFF^ variant (Fig. 3g). siRNA conjugated with a scrambled PS hexamer (siRNA-Scr) showed a modest increase relative to unconjugated siRNA potentially due to non-specific binding afforded by the PS chemistry, but the difference was not statistically significant. Interestingly, R1 and R1^MFF^ seem to also increase AGO2 loading in addition to increasing nuclear uptake, as suggested by the ratio of AGO2-associated guide strand to total nuclear guide strand (Fig. 3h and Extended Data Fig. 3g). R1/R1^MFF^ significantly increased this ratio compared to unconjugated siRNA, while a scrambled PS hexanucleotide control did not alter the ratio. While the mechanism for this enhancement remains to be understood, these results confirm that R1-mediated nuclear accumulation is accompanied by increased accumulation of nuclear AGO2–guide complexes.

## R1 and R1^MFF^ retain nuclear-trafficking and pharmacological activity *in vivo*

To extend this strategy toward systemic delivery, we next evaluated siRNA conjugates targeting murine *Malat1 in vivo*. We first confirmed that incorporation of R1 and R1^MFF^ preserved the silencing activity of a mouse-matched siRNA *in vitro* (Extended Data Fig. 4a). *Malat1*-targeting siRNAs appended with R1 or R1^MFF^ were subsequently administered intravenously (i.v.) to mice, and tissues were collected after 72 h for assessment of *Malat1* silencing using RT-qPCR and RNAscope. Both siRNA-R1 and siRNA-R1^MFF^ exhibited enhanced *Malat1* knockdown across the examined tissues compared with unconjugated siRNA (Fig. 4a). Notably, although siRNA-R1 generally showed slightly greater silencing activity than siRNA-R1^MFF^ *in vitro* (Extended Data Fig. 4a), this trend was less pronounced or reversed *in vivo*, with siRNA-R1^MFF^ exhibiting comparable or slightly greater efficacy in several tissues (Fig. 4a). This observation may reflect improved nuclease resistance conferred by the additional chemical modifications in R1^MFF^, although no statistically significant differences were detected between the two conjugates. Importantly, siRNA conjugated to a scrambled PS hexanucleotide control exhibited no statistically significant enhancement over unconjugated siRNA across all examined tissues (Fig. 4a), suggesting sequence-dependent activity.

**Figure 4:**
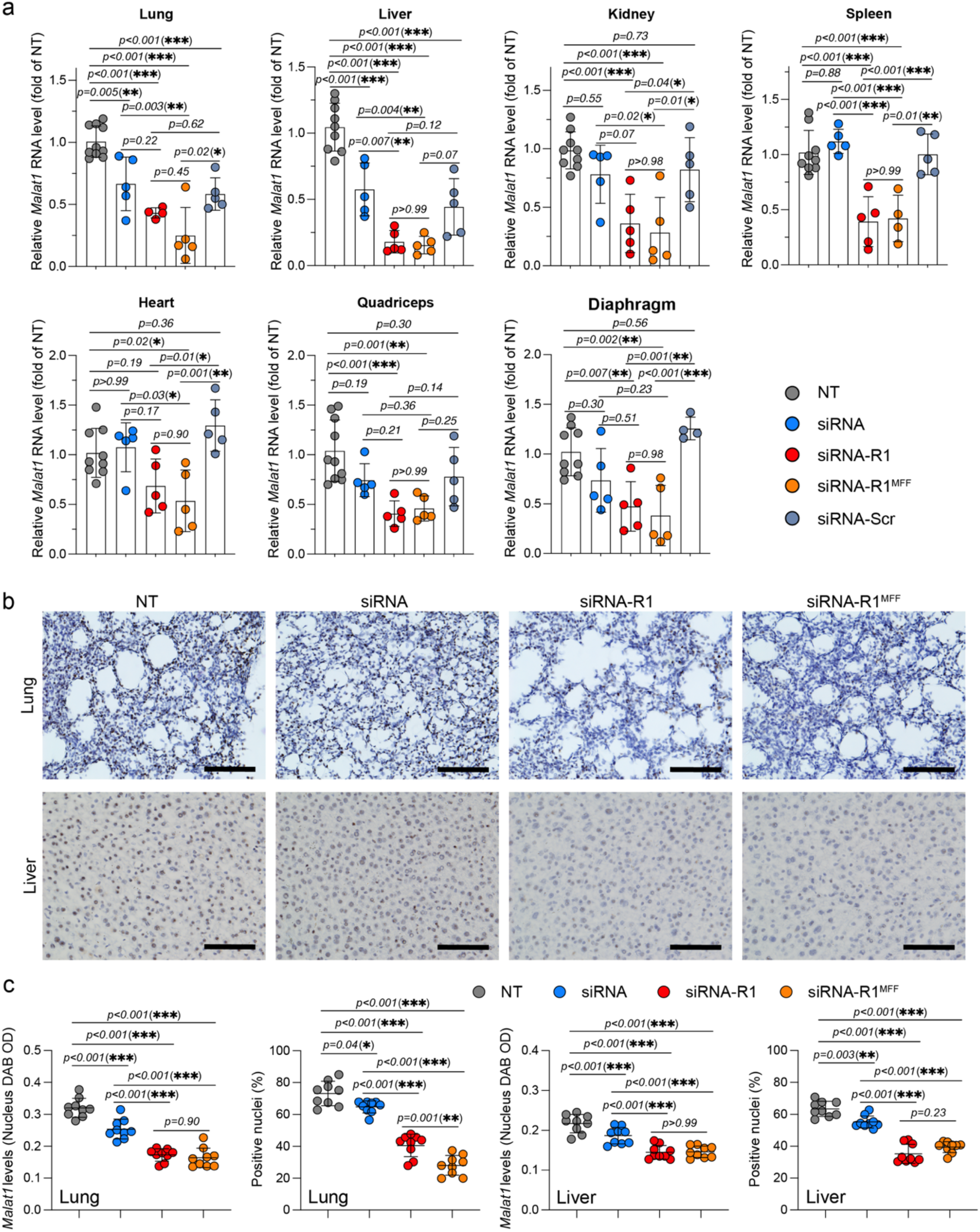
RNA hexamer motif-appended siRNAs enhance *Malat1* silencing *in vivo*. **a,** Quantification of *Malat1* expression across different tissues following systemic administration of unconjugated siRNA, siRNA-R1, siRNA-R1^MFF^ and the scrambled PS motif control (siRNA-Scr), as determined by RT-qPCR (n = 5 mice per group, except for the untreated (NT) group, n = 9 or 10 mice). **b,** Representative RNAscope images showing *Malat1* expression in lung and liver tissue sections following treatment. *Malat1* transcripts were visualized using DAB chromogenic detection with hematoxylin counterstaining (nine images were acquired from three mice per group, with three images per mouse). Scale bars, 100 μm **(b**). **c,** Quantitative analysis of nuclear *Malat1* signals in lung and liver tissue sections based on RNAscope staining, including nuclear DAB staining intensity and the proportion of *Malat1*-positive nuclei. Data are presented as mean ± s.d.; P values were determined by one-way ANOVA followed by Tukey’s post hoc test. *P < 0.05, **P < 0.01, ***P < 0.001.

Next, RNAscope *in situ* hybridization on formalin-fixed, paraffin-embedded (FFPE) tissue sections following systemic administration of the siRNA was conjugates were performed to validate *Malat1* silencing at the tissue level and assess its spatial distribution. Representative images of lung and liver revealed abundant *Malat1* signals predominantly localized within cell nuclei in the untreated control group (Fig. 4b). In contrast, tissue sections from mice treated with siRNA-R1 or siRNA-R1^MFF^ exhibited reduced nuclear *Malat1* signals compared with those from mice receiving unmodified siRNA, as indicated by fewer and less prominent RNAscope-positive puncta (Fig. 4b). Quantitative image analysis further supported this observation, revealing decreased nuclear *Malat1* signal intensity and a reduced proportion of *Malat1*-positive nuclei following treatment with R1- or R1^MFF^-appended siRNA (Fig. 4c). Together, these findings corroborate the RT-qPCR results and provide spatial evidence that the engineered RNA hexamer motifs enhance siRNA-mediated silencing of nuclear-retained *Malat1 in vivo*.

To further investigate the therapeutic applicability of R1/R1^MFF^, we evaluated their ability to enhance exon-skipping oligonucleotide activity in a *Dmd* mouse model. We selected an exon 53-targeting ASO (L31) and generated R1- and R1^MFF^-conjugated derivatives, which were evaluated in both free and bottlebrush polymer-conjugated formats. The bottlebrush polymer platform, termed Brushield, consists of approximately 30 polyethylene glycol (PEG 10 kDa) chains densely grafted onto a central polynorbornene backbone^65,66^. This architecture has been developed for systemic administration to enable prolonged blood exposure and broad tissue distribution^67–74^. We first examined whether R1 and R1^MFF^ retained nucleus-targeting activity after conjugation to Brushield *in vitro*. Both conjugates, each exceeding 300 kDa, produced enhanced nuclear fluorescence signals in HeLa cells and C2C12 myotubes that were only modestly reduced relative to unconjugated R1, as assessed by fluorescence imaging (Extended Data Fig. 4b–d) and isolated-nucleus flow cytometry (Extended Data Fig. 4e–h). Furthermore, biodistribution analysis 14 days post-i.v. administration revealed greater tissue-associated accumulation of Brushield-ASO-R1 than free ASO-R1, (Extended Data Fig. 5a–b), suggesting the addition of R1 does not substantially affect the PK-modifying properties of Brushield^68^.

To systematically assess the contributions of RNA hexamer motifs, mdx4cv mice received a single i.v. administration of the corresponding formulations, followed by muscle tissue collection 2 weeks post-injection (Fig. 5a). Exon 53-skipping efficiency was estimated by RT-PCR band densitometry across seven muscle tissues, including pectoralis (Pec), triceps (Tri), quadriceps (Quad), gastrocnemius (GC), tibialis anterior (TA), heart, and diaphragm (Dia), and defined as the intensity of the skipped product divided by the combined intensities of the skipped and unskipped products. Representative RT-PCR analysis revealed the expected exon-skipped products (Fig. 5b and Extended Data Fig. 6a), whose identities were verified by Sanger sequencing (Fig. 5c). Brushield-conjugated ASOs incorporating R1 or R1^MFF^ exhibited significantly greater exon 53-skipping activity than free L31 and Brushield-L31. Across the seven muscle tissues examined, Brushield-L31-R1^MFF^ achieved a mean skipping efficiency of approximately 42%, compared with 8% for free L31 and 13% for Brushield-L31 (Fig. 5d,e and Extended Data Fig. 6b). Notably, because skipped and unskipped amplicons may differ in amplification efficiency, the calculated skipping efficiencies represent semiquantitative estimates and are used primarily for relative comparisons among various treatments. These findings demonstrate that R1-based motifs remain functional within the Brushield platform and enhance ASO-mediated exon skipping *in vivo*.

**Figure 5:**
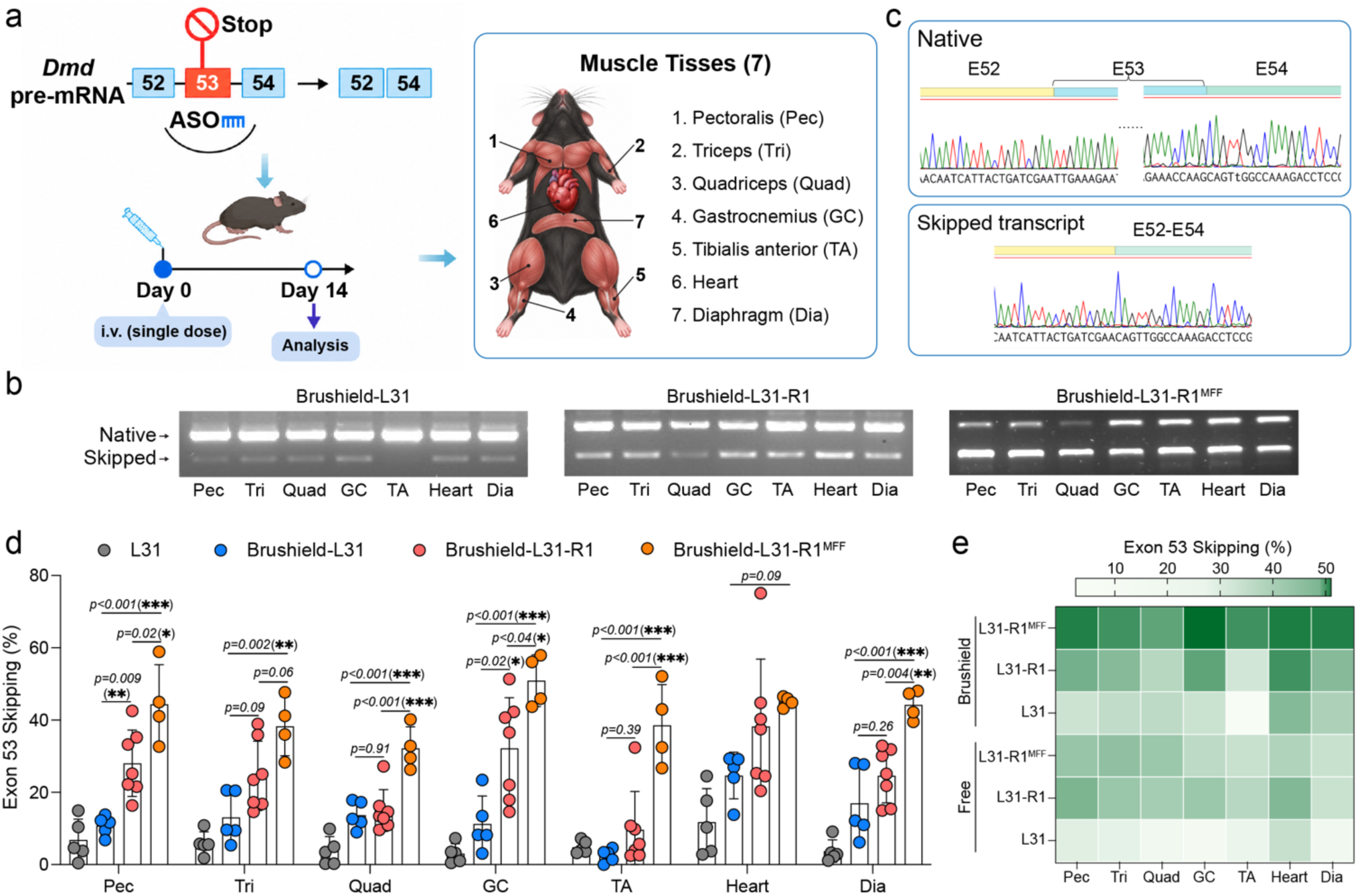
RNA hexamer motifs enhance *Dmd* exon 53 skipping. **a,** Schematic illustration of the experimental design. **b,** Representative RT-PCR gel images showing *Dmd* exon 53 skipping following treatment with the indicated ASO formulations. Full-length and exon 53-skipped PCR products are indicated. **c,** Representative Sanger sequencing results confirming the exon 52–54 junction generated by exon 53 skipping. **d,** Semiquantitative exon 53-skipping efficiency in representative muscle tissues at two weeks after i.v. administration, as determined by RT-PCR band densitometry analysis. **e,** Heatmap summarizing exon 53-skipping efficiency across seven muscle tissues following treatment with free and Brushield-conjugated ASO formulations at two weeks after injection. Data are presented as mean ± s.e.m. (n = 4–7 mice per group). P values were determined by one-way ANOVA followed by Tukey’s post hoc test. *P < 0.05, **P < 0.01, ***P < 0.001.

## R1 and R1^MFF^ induce limited transcriptomic perturbations and are well tolerated *in vivo*

Given the essential roles of hnRNPA1 and hnRNPA2B1 in endogenous RNA processing, we next investigated whether their recruitment by R1/R1^MFF^ interferes with physiological RNA regulation. To this end, we performed transcriptome-wide RNA sequencing in HeLa cells treated with R1, R1^MFF^, a scrambled PS RNA hexanucleotide control (R1-Scr), or left untreated (NT) (Extended Data Fig. 7a,b). Overall, R1 and R1^MFF^ treatment induced predominantly small-magnitude changes in gene expression, with substantially smaller perturbations than those reported following hnRNPA1 or hnRNPA2B1 depletion in published datasets (Fig. 6a,b). When statistical significance was additionally considered (FDR < 0.05 and |log₂ fold change| > 1), only three genes met both criteria following R1 treatment, and none following R1^MFF^ treatment (Extended Data Fig. 7c). Moreover, gene expression changes induced by R1 and R1^MFF^ showed minimal correlation with those associated with hnRNPA1 depletion (Spearman’s ρ = 0.02 and 0.05, respectively) or hnRNPA2B1 depletion (ρ = 0.06 and 0.03, respectively) (Fig. 6c and Extended Data Fig. 7d,e). Together, these results suggest that the R1 motifs do not induce widespread, large-magnitude changes in gene expression.

**Figure 6:**
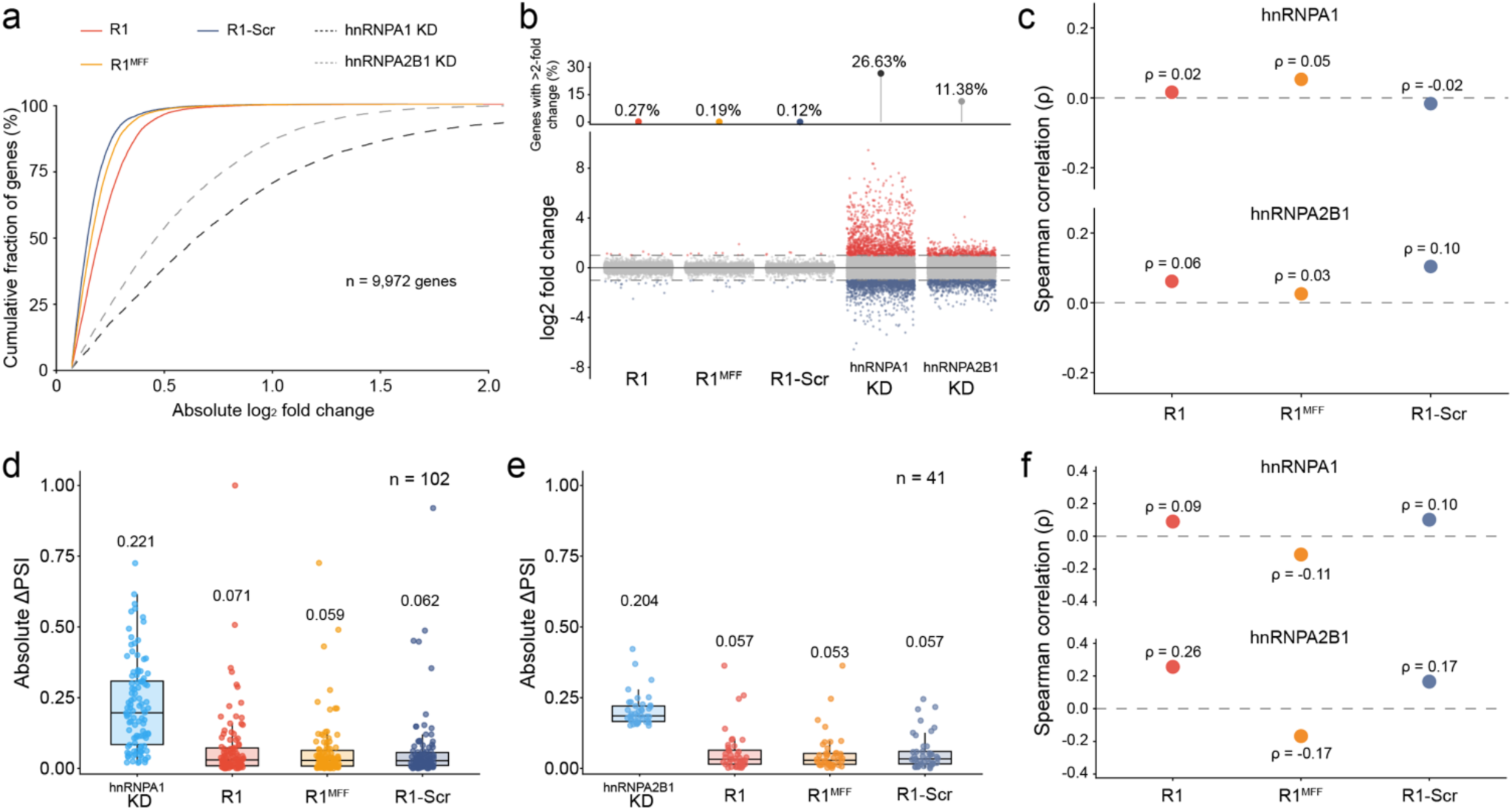
Limited transcriptomic and splicing perturbations following treatment with RNA hexamer motifs. **a,b,** Cumulative distributions (**a**) and distributions (**b**) of gene expression log₂ fold changes in HeLa cells treated with R1, R1^MFF^ or R1-Scr relative to untreated controls, compared with published hnRNPA1- and hnRNPA2B1-knockdown (KD) datasets (n = 9,972 shared genes). The upper panel in **b** indicates the percentage of genes with more than twofold expression changes. **c,** Spearman correlations between treatment-induced and KD-associated gene expression signatures based on signed log₂ fold changes. Correlation coefficients near zero indicate little monotonic association. **d,e,** Absolute changes in percent spliced in (|ΔPSI|) of hnRNPA1-responsive (**e**, n = 102) and hnRNPA2B1-responsive (**d**, n = 41) exons following KD or treatment with R1, R1^MFF^ or R1-Scr. Each dot represents an exon, and numerical annotations indicate mean |ΔPSI|. Box plots show the median and interquartile range, with whiskers extending to the most extreme values within 1.5 times the interquartile range. **f,** Spearman correlations between treatment-induced and KD-associated splicing signatures based on signed ΔPSI values, using the median signed ΔPSI for each treatment when multiple splicing contexts were matched to the same exon.

We next examined whether motif-mediated RBP recruitment perturbs endogenous splicing regulation. Transcriptome-wide analysis identified comparable numbers of differential splicing events across R1-, R1^MFF^- and R1-Scr-treated cells (610, 594 and 665 events, respectively; FDR < 0.05), accounting for approximately 1% of all analyzed splicing events in each treatment-versus-NT comparison (Extended Data Fig. 8a). The magnitude of changes in exon inclusion was similarly limited across all three treatment groups, with median absolute ΔPSI values of 0.016 in all three groups (Extended Data Fig. 8b). To more directly assess potential perturbations of endogenous RBP functions, we examined 102 hnRNPA1-responsive and 41 hnRNPA2B1-responsive cassette exons that could be quantified in our RNA-seq dataset (Fig. 6d,e). Whereas depletion of hnRNPA1 and hnRNPA2B1 produced mean absolute changes in exon inclusion (|ΔPSI|) of 0.221 and 0.204, respectively, substantially smaller changes were observed following R1 treatment (0.071 and 0.057), R1^MFF^ treatment (0.059 and 0.053), or R1-Scr treatment (0.062 and 0.057) (Fig. 6d,e). Furthermore, neither R1 nor R1^MFF^ broadly recapitulated the corresponding RBP depletion-associated splicing signatures, as evidenced by weak correlations in ΔPSI values (|ρ| ≤ 0.26; Fig. 6f and Extended Data Fig. 8c,d). Collectively, these results suggest that R1- and R1^MFF^-mediated recruitment of hnRNPA1 and hnRNPA2B1 is compatible with largely preserved endogenous RNA-processing functions, without inducing widespread transcriptomic or splicing perturbations characteristic of direct RBP depletion. The substantial difference in nuclear concentrations between the oligonucleotides (sub-nM to nM) and endogenous hnRNPA1 (µM)^75–77^ may contribute to the limited functional perturbations observed.

We further evaluated *in vivo* tolerability following systemic administration of siRNA-R1, siRNA-R1^MFF^, free siRNA, and Brushield-conjugated formulations. The Brushield formulations allowed us to assess the tolerability of the hexamer motifs with prolonged blood exposure. Lipopolysaccharide (LPS)-treated mice were included as a positive control for inflammation-associated tissue alterations. Animals were sacrificed 72 h after i.v. administration. Histopathological examination of liver and spleen sections using hematoxylin and eosin (H&E) staining revealed no apparent morphological abnormalities or overt inflammatory changes in mice receiving R1- or R1^MFF^-conjugated oligonucleotides, whereas LPS-treated tissues exhibited inflammatory alterations (Extended Data Fig. 9).

Serum samples collected at the study endpoint were analyzed for a panel of 14 cytokines and chemokines. Mice receiving either free or Brushield-conjugated oligonucleotides showed no significant increase in the measured inflammatory mediators, whereas LPS treatment induced marked elevations in most cytokines and chemokines examined (Extended Data Fig. 10). Consistent with these findings, serum biochemical analyses showed that hepatic injury markers, including alanine aminotransferase (ALT), alkaline phosphatase (ALP), aspartate aminotransferase (AST), renal function markers, including blood urea nitrogen (BUN) and creatinine, and the muscle injury marker creatine kinase (CK), remained within their respective reference ranges (Extended Data Fig. 10). Together with the histopathological observations, these results indicate that engineered RNA hexamer conjugates were well tolerated in both free and Brushield-conjugated formats, with no detectable evidence of acute systemic inflammation or overt organ toxicity.

## Discussion

Achieving efficient nuclear accumulation remains a key barrier for oligonucleotide therapeutics that act on nuclear RNA or pre-mRNA substrates. Inspired by naturally occurring RNA localization mechanisms, we developed engineered RNA hexamer motifs as programmable, sequence-defined elements for RBP-mediated nuclear delivery. These motifs recruit endogenous nucleocytoplasmic shuttling RBPs, enabling therapeutic oligonucleotides to harness native intracellular trafficking machinery for enhanced nuclear accumulation and pharmacological activity. Through chemical optimization and functional perturbation studies, we identified R1 and R1^MFF^ as high-affinity hnRNPA1-binding motifs and implicated hnRNPA1 and hnRNPA2B1 as key mediators of motif-guided nuclear accumulation. Transcriptomic and alternative splicing analysis further revealed limited perturbations of endogenous RNA regulation under the conditions examined. RNA hexamer motif incorporation enhances the activity of oligonucleotides operating through distinct pharmacological mechanisms, including RNase H-dependent ASOs, siRNAs and splice-switching ASOs. In a Duchenne muscular dystrophy mouse model, incorporation of R1^MFF^ tripled ASO-mediated exon 53 skipping across multiple skeletal and cardiac muscle tissues relative to the corresponding formulation without the hexanucleotide motif. Together, these findings establish RNA motif-mediated recruitment of endogenous trafficking proteins as a modular delivery strategy for promoting nuclear accumulation, extending the sequence programmability of oligonucleotide therapeutics beyond molecular target recognition to subcellular localization.

The diversity of RNA recognition preferences, subcellular distributions and trafficking dynamics among endogenous RBPs offers opportunities to refine R1 and expand the repertoire of RNA motif–RBP pairs for intracellular targeting. Further mechanistic investigation of RNA motif–RBP interactions may facilitate the rational design of more effective trafficking elements and enable the extension of sequence-directed delivery to other subcellular compartments. Integration with tissue-selective delivery systems could enable complementary control over tissue distribution and intracellular localization, potentially improving in vivo specificity, pharmacokinetics and therapeutic index. More broadly, repurposing endogenous RNA–protein recognition for intracellular trafficking could establish a new class of RNA-based delivery elements for oligonucleotide therapeutics, gene-editing systems and other nuclear-acting biomolecular medicines.

## Materials and Methods

### General reagents, instruments and resources

Most chemical reagents were purchased from MilliporeSigma or Thermo Fisher Scientific Inc. unless stated otherwise. All chemical reagents, synthesis materials, including controlled-pore glass (CPG) supports, and nucleoside phosphoramidites used for oligonucleotide synthesis were purchased from Glen Research Co., USA, unless otherwise specified. The 5′-DMT-2′-PivOM (N-PAC)-protected RNA phosphoramidites used for the synthesis of unmodified RNA oligonucleotides were obtained from ChemGenes Co., USA. All primers for PCR in this work were ordered from Integrated DNA Technologies, Inc. All general cell culture media, fetal bovine serum, penicillin–streptomycin and 0.25% trypsin-EDTA were purchased from Gibco.

General instruments include MiliQ water system (UltraFiltronics), NanoDrop ND-2000 spectrophotometer (Thermo Fisher Scientific Inc.), Centrifuge (Eppendorf, Beckman), Lyophilizer (Labconco Co.), CytoFLEX flow cytometer (Beckman). Unless otherwise indicated, all experiments were performed with at least three biological replicates.

### Oligonucleotide Synthesis

All oligonucleotides used in this work were either synthesized in-house using a Dr. Oligo 48 DNA/RNA synthesizer (Biolytic Lab Performance, Inc., Fremont, CA) or purchased from SynOligo Biotech Inc. Oligonucleotides were synthesized on CPG supports using standard solid phase phosphoramidite chemistry according to sequence-specific synthesis programs. Following synthesis, the oligonucleotides were cleaved from the CPG supports and deprotected by incubation in aqueous ammonium hydroxide (28% NH₃ in H₂O) at room temperature overnight. The crude products were purified by reversed-phase high-performance liquid chromatography using a Waters Breeze 2 HPLC system (Waters Corporation, Milford, MA, USA) equipped with a Symmetry C18 reversed-phase column (3.5 μm, 4.6 × 75 mm) and a Waters 2998 photodiode array detector. Purification was performed using 0.1 M triethylammonium acetate (TEAA) buffer and acetonitrile as the mobile phases. Following purification, the residual 5′-dimethoxytrityl protecting group was removed by incubation with 20% (v/v) acetic acid in water for 1 h. The detritylated products were subsequently extracted three times with ethyl acetate to remove the released dimethoxytrityl species and other hydrophobic impurities. For the synthesis of fluorescently labeled or conjugation-ready oligonucleotides, 3′-Cy5-modified CPG and 3′-azide-modified CPG supports were used to introduce Cy5 and azide groups, respectively, at the 3′ terminus. Oligonucleotides containing a 5′-dibenzocyclooctyne (DBCO) group were prepared by incorporating a 5′-DBCO-TEG phosphoramidite during the final coupling cycle of the synthesis program, enabling subsequent strain-promoted azide–alkyne cycloaddition reactions. Purified oligonucleotides were quantified by measuring absorbance at 260 nm using a NanoDrop. For siRNA duplex preparation, equimolar amounts of the sense and antisense strands were mixed in Nuclease-Free Duplex Buffer (Integrated DNA Technologies, 11-01-03-01). The mixture was heated to 90 °C for 10 min and then gradually cooled to room temperature at a rate of 0.1 °C/s to promote duplex annealing. After annealing, the siRNA duplexes were desalted and buffer-exchanged using centrifugal ultrafiltration devices (Sigma-Aldrich) with an appropriate molecular-weight cutoff. The samples were washed with nuclease-free water for at least 3 cycles and recovered according to the manufacturer’s instructions. The products were then lyophilized and stored at −20 °C until further use.

### Microscale Thermophoresis (MST) Binding Assay

MST binding measurements were performed using Cy5-labeled oligonucleotides at a final concentration of 10 nM in binding buffer composed of 1× PBS (pH 7.4) and 0.1% Triton X-100. A serial dilution of target proteins was prepared, covering a concentration range from 1000 nM to 0.03 nM. The tested proteins in this work included hnRNPA1 (Proteintech, Ag1656), hnRNPA2B1 (Proteintech, Ag6699), FUS/TLS (Proteintech, Ag2150), HuR (Proteintech, Ag2249), hnRNPE1 (Proteintech, Ag6007), TDP43 (SinoBiological, T74-34G), hnRNPK (Proteintech, Ag22888), LIN28 (Proteintech, Ag2312), PABP (Proteintech, Ag1422), hnRNPAB (Proteintech, Ag35010), PTBP1 (Proteintech, Ag28404), TIA1 (Proteintech, Ag25304), hnRNPL (Proteintech, Ag13211). The protein-oligonucleotide mixtures were loaded into Monolith NT.115 standard capillaries and analyzed using a Monolith NT.115 instrument (NanoTemper Technologies, Munich, Germany). Measurements were conducted at medium MST power and 100% excitation power. Binding data were processed using MO.Affinity Analysis Software (version 2.3, NanoTemper Technologies), with the MST-on time set to 1.5 seconds.

### Cell Culture, Cellular uptake and Fluorescence Imaging

HeLa, human DM1 patient-derived fibroblasts (GM03989; Coriell Institute for Medical Research), AML12 mouse hepatocytes (alpha mouse liver 12; ATCC, CRL-2254), and C2C12 mouse myoblasts (ATCC, CRL-1772) were maintained and passaged according to the culture conditions recommended by the respective suppliers. Cells were maintained at 37 °C in a humidified incubator with 5% CO₂, and the culture medium was refreshed every 2 days. Cells were passaged using 0.25% trypsin containing 2.21 mM EDTA.

For cellular uptake, cells were seeded into 24-well plates containing 0.5 mL of complete culture medium per well and incubated at 37 °C for 24 h. When the cells reached approximately 80% confluence, they were washed twice with PBS. Cy5-labeled RNA hexamer motifs (R1 or R1^MFF^), oligonucleotides conjugates, Brushield-formulated samples, or the corresponding control samples were added to the culture medium at a final oligonucleotide concentration of 1 μM and incubated overnight at 37 °C. Cells were then washed three times with PBS and detached by trypsinization. The resulting cell suspensions were collected in 2 mL of PBS per well and centrifuged at 1,000 rpm for 5 min. Cell pellets were resuspended in 0.5 mL of PBS and analyzed using a flow cytometer.

For nuclear localization studies, cells were seeded into 24-well glass-bottom plates containing 0.5 mL of complete culture medium per well and incubated at 37 °C for 24 h. Following sample treatment and incubation under the same conditions used for the cellular uptake studies, cells were washed three times with PBS and fixed with 4% paraformaldehyde for 30 min at room temperature. The fixed cells were then washed with PBS and stained with Hoechst 33342 for 10 min. Fluorescence images were acquired using an LSM-880 confocal laser scanning microscope (Carl Zeiss Ltd.). Identical imaging parameters were used for all samples within each experiment.

For evaluation of oligonucleotide therapeutic efficacy, cells were seeded into 24-well plates containing 0.5 mL of complete culture medium per well and incubated at 37 °C for 24 h. When the cells reached approximately 80% confluence, they were washed twice with PBS. Oligonucleotides conjugates, Brushield-formulated oligonucleotides, or the corresponding control samples were then administered either by transfection or gymnotic delivery at the indicated concentrations. Cells were incubated for 72 h at 37 °C before RNA extraction and subsequent gene-expression analysis.

### Nuclear Isolation and Flow Cytometry

Following cell seeding, sample treatment, and incubation under the same conditions used for the cellular uptake studies, cells were washed three times with PBS and detached by trypsinization. The collected cells were washed and pelleted by centrifugation. Nuclei were then isolated using the Nuclei EZ Prep Nuclei Isolation Kit (Sigma-Aldrich, NUC101) according to the manufacturer’s instructions. The isolated nuclei were resuspended in Nuclei EZ storage buffer and diluted with PBS as needed before subsequent flow-cytometric analysis.

### siRNA-mediated knockdown of RBPs and analysis of R1/R1^MFF^ nuclear uptake

To evaluate the functional contribution of candidate RBPs to the nuclear uptake of R1 and R1^MFF^, HeLa cells were maintained under the culture conditions described above and seeded in 12-well plates. After 2 days of culture, cells were transfected with siRNAs targeting HNRNPA1 (Thermo Fisher Scientific, s223858), HNRNPA2B1 (Thermo Fisher Scientific, s6713), or FUS (Thermo Fisher Scientific, s533595) using Lipofectamine RNAiMAX Transfection Reagent (Thermo Fisher Scientific, 13778100) according to the manufacturer’s instructions. Each siRNA was applied at a final concentration of 1 nM. Cells transfected with a non-targeting siRNA (Thermo Fisher Scientific, 4390843) were used as controls.

After 48 h of siRNA treatment, the transfection medium was replaced with fresh culture medium containing Cy5-labelled R1 or R1^MFF^ at a final concentration of 1 μM. Cells were incubated overnight at 37 °C. The cells were then harvested, and nuclei were isolated according to the procedure described above. Nuclear accumulation of R1 or R1^MFF^ was subsequently quantified by flow cytometry using the isolated nuclei. Fluorescence intensity was compared between RBP-knockdown and control groups to assess the contribution of each candidate RBP to nuclear uptake.

### Construction and validation of hnRNPA1 knockout Hela cell line

hnRNPA1-knockout HeLa cells were generated using a CRISPR–Cas9 plasmid-based genome-editing approach. HeLa cells were seeded in 24-well plates and cultured until they reached approximately 80% confluence. Cells were then transfected with a CRISPR–Cas9 plasmid encoding an sgRNA targeting the human hnRNPA1 gene (hnRNPA1 Validated sgRNA vector, SKO0528, Creative Biogene) using Lipofectamine™ 3000 (Thermo Fisher Scientific, L3000001) according to the manufacturer’s instructions. The sgRNA sequence was [5′-TGCCGTCATGTCTAAGTCAG-3′]. At 24 h after transfection, cells were subjected to selection with puromycin (Thermo Scientific, J67236) at 1 µg/mL for 3 days. Surviving cells were allowed to recover and expand in complete culture medium subsequently. Single-cell-derived clones were isolated by limiting dilution and cultured individually. Briefly, the selected cells were dissociated into a single-cell suspension, counted, and serially diluted in complete culture medium to a concentration corresponding to approximately 0.5 cell per well. The diluted cell suspension was distributed into 96-well plates at 100-200 μL per well. Wells were examined by microscopy after seeding, and wells containing a single isolated cell were identified and recorded. The medium was carefully replaced or supplemented every 3-4 days without disturbing the developing colonies. After approximately 1–2 weeks, colonies derived from individual cells were sequentially expanded from 96-well plates into larger culture vessels.

Genome editing at the hnRNPA1 target locus was evaluated by PCR amplification followed by Sanger sequencing. Genomic DNA was isolated from expanded clones using Monarch® Spin gDNA Extraction Kit (New England Biolabs, T3010S). A region spanning the sgRNA target site was amplified using Q5^®^ High-Fidelity DNA Polymerase (New England Biolabs, M0492S) and the following primers: forward, 5′-[CAATGGACTCCAAGGGGTGG]-3′; reverse, 5′-[TATGCTGGAGTTGGGAGTGC]-3′. PCR products were analyzed by agarose gel electrophoresis, purified using Monarch Spin DNA Gel Extraction Kit (New England Biolabs, T1120S), and subjected to bidirectional Sanger sequencing using the amplification primers. Sequencing chromatograms were aligned with the wild-type hnRNPA1 reference sequence to identify insertions or deletions at the CRISPR-Cas9 cleavage site. Clones carrying indels predicted to disrupt the hnRNPA1 coding sequence were selected for further analysis. Where mixed sequencing traces were observed, the chromatograms were analyzed using ICE (https://ice.synthego.com/) to estimate the major indel species and frameshift frequency.

Loss of hnRNPA1 protein expression was assessed by western blotting using anti-hnRNPA1 primary antibody (Thermo Fisher Scientific, MA5-35132). Briefly, cells were lysed in RIPA buffer (Thermo Fisher Scientific, 89900) supplemented with protease inhibitors (Thermo Fisher Scientific, 78440). Equal amounts of total protein were subjected to SDS-PAGE, followed by transfer to a membrane and immunoblotting with the indicated primary antibody. Histone H3 (Cell Signaling Technology, 14269S) was used as an internal reference control. Clones showing undetectable or markedly reduced hnRNPA1 protein expression were selected for subsequent experiments.

### Synthesis of bottlebrush polymer conjugates

All bottlebrush polymers used for the preparation of Brushield-formulated oligonucleotides were azide-functionalized bottlebrush copolymers containing an average of two azide groups per polymer and were synthesized according to a previously established method developed in our laboratory^65,70^. Typically, azide-functionalized brush copolymer (50 nmol, corresponding to 100 nmol of azide groups) was dissolved in 500 µL of 1 M NaCl solution. DBCO-modified oligonucleotides (100 nmol), dissolved in 200 µL of 1 M NaCl solution, were then added at a 1:1 molar ratio of DBCO to azide groups. The reaction mixture was incubated overnight at 50 °C with gentle shaking in a Thermomixer (Eppendorf).

### Animal studies

All animal protocols were approved by the Institutional Animal Care and Use Committee of Northeastern University and carried out under pathogen-free conditions in the animal facility of Northeastern University and in accordance with the National Institutes of Health animal care guidelines (protocol number: 22-0309, 24-0827R).

For in vivo evaluation of *Malat1* silencing, 6-8 weeks old female C57BL/6J mice (JAX, Strain #: 000664) received a single intravenous tail-vein injection of free or Brushield-conjugated *Malat1*-targeting siRNA formulations at a dose of 20 nmol per mouse. The formulations included unmodified siRNA, siRNA-R1, siRNA-R1^MFF^ and scrambled-motif-conjugated siRNA (siRNA-Scr), with corresponding Brushield-conjugated formulations evaluated in parallel. Untreated mice served as negative controls.

Lipopolysaccharide (LPS, 2 mg kg⁻¹) was administered intravenously 8 h before sample collection as a positive control for systemic inflammation. At 72 h post-injection of siRNA formulations, blood samples were collected, followed by euthanasia via CO₂ inhalation and harvesting of major organs for downstream analysis. Tissue samples were collected for RT-qPCR analysis of Malat1 expression, while lung and liver tissues from the indicated treatment groups were additionally processed for RNAscope in situ hybridization. Serum was isolated from the collected blood samples for systemic toxicity assessment, including cytokine and chemokine profiling (Eve Technologies Corporation) and measurement of biochemical markers of hepatic and renal function (IDEXX Laboratories, Inc.). Liver and spleen tissues were also collected for preparing formalin-fixed, paraffin-embedded (FFPE) mouse tissue sections and hematoxylin and eosin (H&E, iHisto) to evaluate potential histopathological alterations.

For *Dmd* exon 53 skipping, free and Brushield-conjugated ASO formulations were evaluated in 7–9-week-old mdx4cv mouse model of *Dmd* (B6Ros.Cg-Dmd^mdx-4Cv^/J, The Jackson Laboratory, Strain #: 002378). Mice received a single intravenous tail-vein injection of exon 53-targeting ASO (L31) formulations, including L31, L31-R1 and L31-R1^MFF^, as well as their corresponding Brushield-conjugated formulations, at a dose of 40 nmol per mouse. At 2 weeks post-injection, mice were euthanized, and seven muscle tissues, including pectoralis, triceps, quadriceps, gastrocnemius, tibialis anterior, heart and diaphragm, were harvested for downstream RT-PCR analysis.

### Biodistribution

The in vivo biodistribution of free ASO-R1 and Brushield-ASO-R1 was evaluated following systemic administration in mice. Cy5-labeled oligonucleotide formulations were administered via intravenous tail-vein injection at a dose of 40 nmol per mouse. At 14 days post-injection, mice were euthanized, and major organs and muscle tissues were harvested for ex vivo fluorescence imaging using IVIS Lumina II imaging system (Caliper Life Sciences, Inc. MA, USA)). Quantitative biodistribution analysis was performed using a previously reported method with modifications^69^. Briefly, harvested tissues were homogenized in buffer containing 10 mM Tris pH 7.4 and 0.5% Triton X-100 at a ratio of 100 mg of tissue per milliliter of buffer. Aliquots (50 µL) of each tissue homogenate were transferred into a 96-well plate for fluorescence measurement. Matrix-matched calibration standards were prepared by spiking serial dilutions of Cy5-labeled ASO-R1 or Brushield-ASO-R1 at known concentrations into corresponding tissue homogenates from untreated mice. Separate calibration curves were generated for each formulation to account for differences in fluorescence responses between free and Brushield-conjugated oligonucleotides. Tissue associated oligonucleotide levels were calculated from the corresponding calibration curves and expressed as the percentage of the injected dose per milligram of tissue (%ID/mg).

### RNA extraction and RT-PCR/RT-qPCR

Total RNA from cultured cells was extracted using the Quick-RNA miniprep Kit (Zymo Research, R1055) according to the manufacturer’s instructions. For tissue samples, organs were collected, sectioned as required, flash-frozen in liquid nitrogen, and stored at −80 °C until processing. Individual tissue samples were homogenized in the kit lysis buffer supplemented with 1% β-mercaptoethanol using a BeadBlaster 24R Microtube Homogenizer (Benchmark Scientific, Sayreville, NJ, USA). Total RNA was subsequently extracted using the RNeasy Fibrous Tissue Mini Kit (QIAGEN, 74704) according to the manufacturer’s protocol. RNA concentration and purity were assessed by measuring absorbance at 260 and 280 nm using a NanoDrop spectrophotometer. One-step quantitative reverse transcription PCR (RT-qPCR) was performed using the iTaq Universal One-Step RT-qPCR Kit (Bio-Rad, 1725251). Relative *MALAT1* expression was determined by comparing its quantification cycle (Cq) values with those of the reference gene *GAPDH* using the 2^−ΔΔCt^ method. One-step reverse transcription polymerase chain reaction (RT-PCR) was performed using the SuperScript IV One-Step RT-PCR System (Invitrogen^TM^, 12594100). RT-PCR products were separated and analyzed analyzed and separated by agarose gel electrophoresis, and exon 53-skipping efficiency was calculated from the relative band intensities of the exon-skipped and full-length products using the following equation:

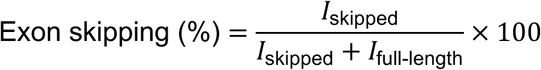

where *I*_skipped_ and *I*_full-length_ represent the band intensities of the exon-skipped and full-length products, respectively. Both exon-skipped and full-length bands were excised from the agarose gel, purified by Monarch^®^ Spin DNA Gel Extraction Kit (New England Biolabs, T1120S) and subjected to Sanger sequencing (Quintara Biosciences) to confirm respective exon junctions and validate the identity of the amplified products.

All reactions were conducted according to the manufacturers’ recommended protocols using gene-specific primers as shown in Supplementary Tables 2.

### Nuclear AGO2 RNA immunoprecipitation (RIP) and guide-strand quantification

AML12 cells were cultured in 100-mm dishes and treated with the indicated siRNA constructs (1 µM) under gymnotic delivery conditions. Cells were harvested, and cytoplasmic and nuclear fractions were separated using the Nuclear Extract Kit (Active Motif, 40010). Nuclear extracts were prepared under RNA-preserving conditions in the presence of protease and RNase inhibitors (Invitrogen, AM2694). Fraction quality was assessed by immunoblotting using histon H3 (1B1B2; Cell Signaling Technology, 14269S) and α-tubulin (DM1A; Cell Signaling Technology, 3873S) as nuclear and cytoplasmic markers, respectively.

For AGO2 RNA immunoprecipitation (RIP), 50 µL of nuclear extract was incubated with an anti-AGO2 rabbit monoclonal antibody (C34C6, Cell Signaling Technology, 2897S) and Dynabeads^TM^ Protein G magnetic beads (Invitrogen^TM^, 10003D; 25 µL per reaction). Parallel immunoprecipitation using rabbit monoclonal IgG (DA1E, Cell Signaling Technology, 3900S) served as negative control. Immunoprecipitation was performed at 4 °C in RIP buffer containing (20 mM Tris-HCl (pH 7.5), 150 mM KCl, 2 mM MgCl_2_ and 0.1% IGEPAL CA-630 (Sigma, I8896-50ML), supplemented with freshly added protease and RNase inhibitors. An aliquot of the nuclear extract (10 µL) was retained before immunoprecipitation as the nuclear input. Following immunoprecipitation and washing, 85% of the recovered beads were subjected to RNA extraction, while the remaining 15% were used for western blotting to assess the specificity of AGO2 immunoprecipitation (Extended Data Fig. 3h,i).

Total RNA, including small RNAs, was isolated from nuclear input, AGO2 immunoprecipitates and IgG immunoprecipitates using the miRNeasy Micro Kit (QIAGEN, 217084) and eluted in 14 µL of RNase-free waster. The siRNA guide strand was quantified by sequence-specific stem-loop reverse transcription followed by quantitative (RT-qPCR) using a Custom TaqMan Small RNA Assay (Applied Biosystem, 4398987, Assay ID: CTFVNAX). Reverse transcription was performed using the TaqMan MicroRNA Reverse Transcription Kit (Applied Biosystems, 4366596) on a T100 Thermal Cycler (Bio-Rad). Quantitative PCR was performed using TaqMan Fast Advanced Master Mix (Applied Biosystems, 4444556) on a C1000 Touch Thermal Cycler equipped with a real-time fluorescence detection module (Bio-Rad).

Synthetic guide-strand oligonucleotides at defined concentrations (0.1∼10 pM) were used to generate standard curves for guide-strand quantification (Extended Data Fig. 3e). Sample concentrations were interpolated from the corresponding batch-specific standard curves. To account for differences in total nuclear guide-strand abundance, AGO2-associated guide RNA was further normalized to the matched nuclear input, with correction for samples dilution and the nuclear extract equivalents used for RNA isolation.

### Western Blot

Protein concentrations were determined using the Pierce Dilution-Free Rapid Gold BCA Protein Assay Kit (Thermo Scientific, Cat. No. A55861). Protein samples were mixed with Laemmli sample buffer (Bio-Rad, 1610747) under reducing conditions and separated by SDS-PAGE using Mini-PROTEAN TGX precast protein gels (Bio-Rad, 4561096 and 4561093). Proteins were subsequently transferred onto polyvinylidene difluoride (PVDF) membranes via Trans-Blot Turbo Mini 0.2 µm PVDF Transfer Packs (Bio-Rad, 1704156). The membranes were blocked with 1% Casein in Tris Buffered Saline (TBS) (Bio-Rad, 1610782) and incubated with the indicated primary antibodies overnight at 4 °C, followed by washing with Tris-buffered saline containing 0.1% Tween 20 (TBST) and incubation with the corresponding horseradish peroxidase (HRP)-conjugated secondary antibodies, including anti-rabbit IgG (Cell Signaling Technology, 7074) and anti-mouse IgG (Cell Signaling Technology, Cat. No. 7076). Protein bands were visualized using an enhanced chemiluminescence (ECL) substrate (Thermo Fisher Scientific, 32209) and ChemiDoc MP Imaging System (Bio-Rad).

### RNAscope

Detection of *Malat1* RNA was performed on FFPE lung and liver tissue sections using the RNAScope 2.5 HD Reagent Kit-BROWN (Advanced Cell Diagnostics/Bio-Techne, 322310) according to the manufacturer’s instructions. A mouse *Malat1*-specific probe (RNAscope™ Probe-Mm-Malat1-O1; 460241) was used for target detection. Signal was visualized by DAB chromogenic detection and sections were counterstained with hematoxylin. Brightfield images were acquired by ZEISS Widefield Microscopy and quantified using QuPath^78^ software with identical analysis parameters applied across experimental groups.

### RNA sequencing and bioinformatic analysis

Total RNA was extracted from HeLa cells treated with R1, R1^MFF^, or a scrambled PS RNA hexanucleotide control (R1-Scr), together with untreated (NT) controls. Three independent biological replicates were collected for each condition, yielding a total of 12 samples. RNA sequencing was performed by Novogene Corporation Inc. using poly(A)-enriched mRNA libraries and paired-end 150-bp sequencing (PE150). Raw reads were filtered to remove adapter-containing and low-quality reads and aligned to the human reference genome. Differential gene-expression analysis was performed using DESeq2, with a Benjamini–Hochberg-adjusted P value (FDR) < 0.05 considered statistically significant. Genes with FDR < 0.05 and an absolute log₂ fold change > 1 were classified as differentially expressed genes with substantial expression changes. Principal component analysis (PCA), pairwise sample correlation analysis was performed to assess global transcriptomic changes.

Alternative-splicing analysis was performed using two biological replicates per condition. Differential splicing events, including skipped exons (SE), mutually exclusive exons (MXE), alternative 5′ splice sites (A5SS), alternative 3′ splice sites (A3SS) and retained introns (RI), were identified using rMATS, with FDR <0.05 considered significant. For global analysis of changes in exon inclusion, SE events were matched across the three treatment-versus-NT comparisons using gene identifiers, chromosome, strand and genomic coordinates of the cassette exon and its flanking exons, yielding 35,932 shared SE events. To assess potential interference with endogenous RBP functions, gene-expression and alternative-splicing changes were compared with published hnRNPA1 and hnRNPA2B1 knockdown (KD) datasets from HeLa cells^79–81^. Gene-expression changes were compared across 9,972 shared genes using log₂ fold changes and Spearman correlation analysis. The proportions of genes exhibiting more than twofold expression changes were calculated using an absolute log₂ fold-change threshold of 1, without an additional statistical significance filter. For RBP-associated splicing analysis, hnRNPA1-responsive cassette exons were obtained from a published KD dataset, whereas hnRNPA2B1-responsive cassette exons were selected using an absolute KD-associated ΔPSI > 0.15. Genomic coordinates were harmonized to the hg38 reference assembly using liftOver where necessary. Reference cassette exons were matched to the shared SE events using gene identities and cassette-exon genomic coordinates, yielding 102 hnRNPA1-responsive and 41 hnRNPA2B1-responsive exons. For exons with multiple matched splicing contexts, the maximum |ΔPSI| was used to quantify the magnitude of treatment-induced splicing changes, whereas the median ΔPSI was used for Spearman correlation analysis. Sensitivity analyses using alternative context-aggregation approaches and exons represented by a single splicing context were performed to assess the robustness of the correlation results. All correlation significance tests were two-sided.

## Use of AI-assisted tools

Portions of the schematic illustrations were generated with the assistance of BioRender and ChatGPT (OpenAI). ChatGPT was also used for language editing and polishing of manuscript. The authors reviewed and revised all AI-assisted content and take full responsibility for the final manuscript.

## Data Availability

The RNA-seq data generated in this study have been deposited in the Gene Expression Omnibus (GEO) under accession number GSE358574. Source data are provided with this paper.

## Acknowledgments

We thank the Institute for Chemical Imaging of Living Systems of Northeastern University and Dr. Guo-Xin Rong for their assistance with microscopy imaging and flow cytometry. We also thank Prof. Heather Brenhouse (Department of Psychology, Northeastern University) and her laboratory members, Caitlyn Cody and Angarika Balakrishnan, for their valuable guidance and technical support with RNAscope experiments. We also appreciate Prof. Ambika Baypayee (Department of Bioengineering, Northeastern University) for the support of MST Binding Assay.

## Author contributions

R.C., Y.L. and K.Z. conceived the research studies. Y.F. contributed materials and analysis tools, R.C. and Y.L. conducted experiments, R.C. and Y.L. performed data analyses. R.C., Y.L. and K.Z. wrote the manuscript. K.Z. supervised the work. All authors contributed to the editing of the manuscript.

---

**Extended Data Figure 1:**
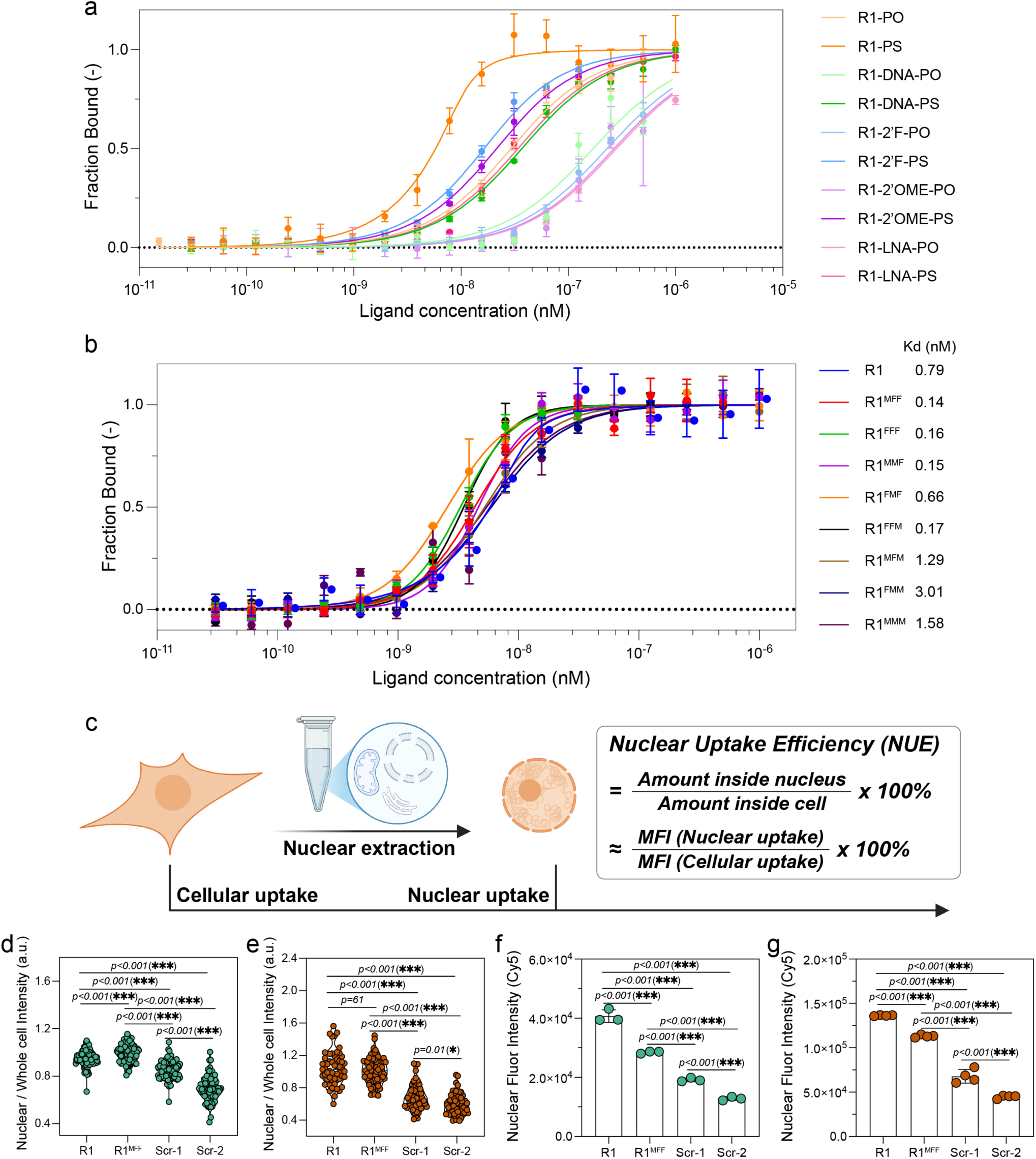
**a**, hnRNPA1 binding affinity curves of uniformly modified R1 variants. b, hnRNPA1 binding affinity curves of position-selectively modified R1 variants. c, Schematic methodology of nuclear uptake efficiency of cargo based on cellular uptake and isolated-nucleus flow cytometry analysis of nuclear accumulation. d,e, Image-based quantification of nucleus/whole cell fluorescence intensity ratios for selected RNA hexamer motifs, including R1 and R1^MFF^, in epithelial cells (HeLa, d) and human DM1 patient-derived fibroblasts (e) after oligonucleotides treatment. f,g, Isolated-nucleus flow cytometry analysis to evaluate nuclear accumulation of selected RNA hexamer motifs, including R1 and R1^MFF^, in epithelial (HeLa, f) and human DM1 patient-derived fibroblasts (g). Data are presented as mean ± s.d., except for the Kd data in panels a and b, which represent the global fit of three independent experiments with the confidence error bars derived from the multi-target fit. P values were determined by one-way ANOVA followed by Tukey’s post hoc test. *P < 0.05, **P < 0.01, ***P < 0.001. For d and e, n = 50–100 cells from three independent biological replicates per group. For f and g, n = 3 and 4 independent biological replicates per group, respectively.

**Extended Data Figure 2:**
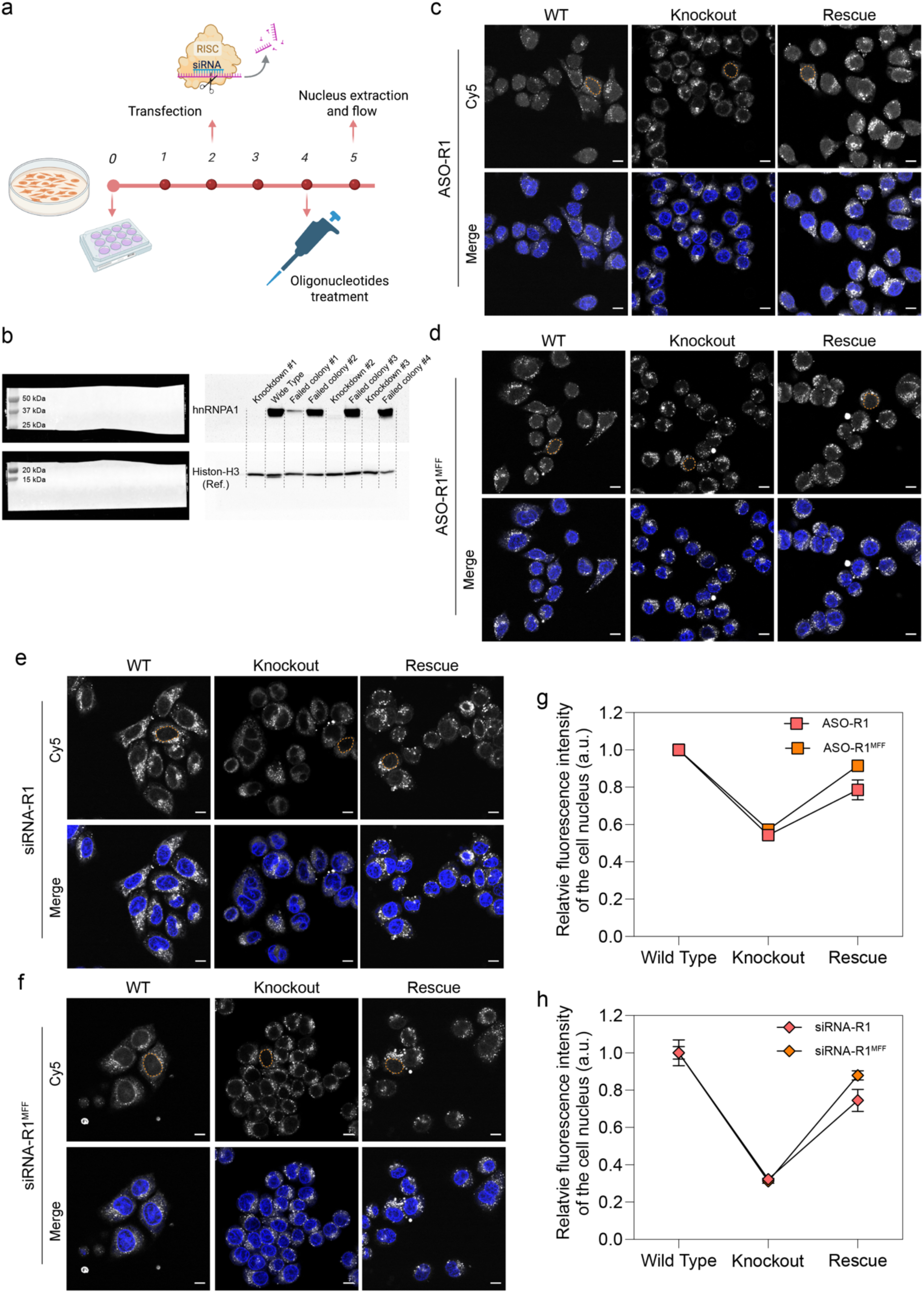
**a**, Cellular assay workflow for evaluating the functional contribution of candidate RBPs to nuclear import. Cells were subjected to siRNA-mediated RBP knockdown before treatment with R1- or R1MFF-modified cargoes. **b**, Uncropped Western blot images used to validate hnRNPA1 knockout cell clones. **c–h**, Fluorescence imaging (**c–f**) and isolated-nucleus flow cytometry analysis (**g** and **h**) of hnRNPA1 loss-and-rescue experiments, showing reduced nuclear import of R1- and R1^MFF^-conjugated oligonucleotides in hnRNPA1 knockout cells and restoration after hnRNPA1 overexpression. Scale bars, 10 μm (**c-f**). Data are presented as mean ± s.d. for **g** and **h**.

**Extended Data Figure 3:**
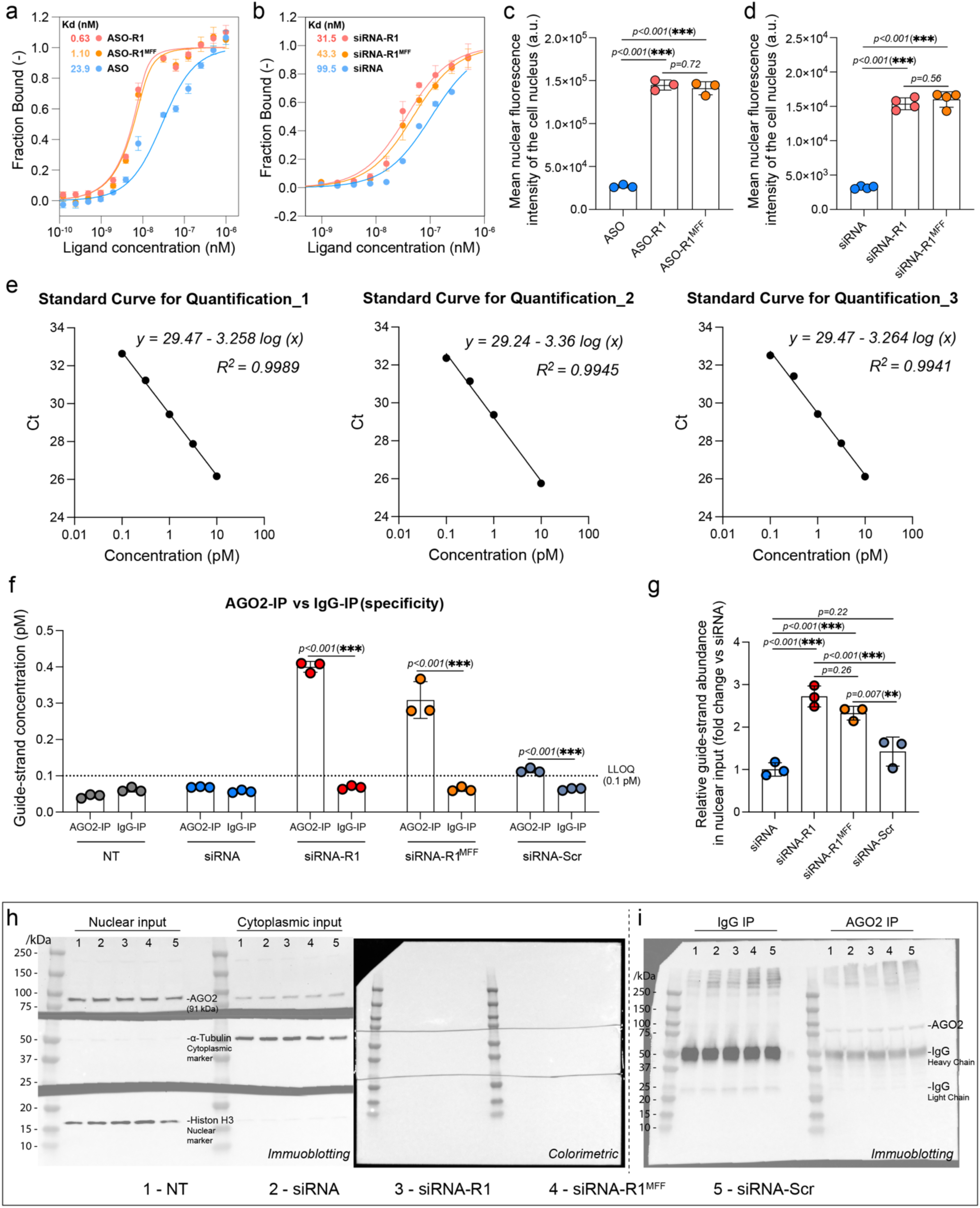
**a,b**, hnRNPA1 binding affinities of unconjugated and R1/R1^MFF^-conjugated MALAT1-targeting ASO (**a**) and siRNA (**b**). **c,d**, Isolated-nucleus flow cytometry analysis showing enhanced nuclear accumulation of RNA hexamer motif-conjugated ASO (**c**, n = 3 replicates per group) and siRNA (**d**, n = 4 replicates per group) targeting MALAT1. **e**, Standard curves for stem-loop RT-qPCR quantification. **f,g**, Quantification of siRNA guide-strand concentration in both AGO2 IP and IgG IP (**f**),) and relative abundance in nuclear input fractions (**g**) following treatment with unconjugated or RNA hexamer motif-conjugated siRNAs. (n = 3 replicates per group) **h**, Western blot validation of subcellular fractionation and AGO2 immunoprecipitation. Representative Western blot images (left) and colorimetric image of the corresponding combined cropped images (right) of AGO2, histone H3 and α-tubulin in cytoplasmic (Cyto) and nuclear (Nuc) fractions of AML12 cells treated with the indicated siRNA constructs. Histone H3 and α-tubulin served as nuclear and cytoplasmic markers, respectively. **i**, Representative Western blots of AGO2 in nuclear AGO2 immunoprecipitates (AGO2-IP) and matched IgG immunoprecipitates (IgG-IP) to assess the specificity of AGO2 immunoprecipitation. Data are presented as mean ± s.d., except for the K_d_ data in panels **a** and **b**, which represent the global fit of three independent experiments with the confidence error bars derived from the multi-target fit. P values were determined by one-way ANOVA followed by Tukey’s post hoc test. *P < 0.05, **P < 0.01, ***P < 0.001.

**Extended Data Figure 4:**
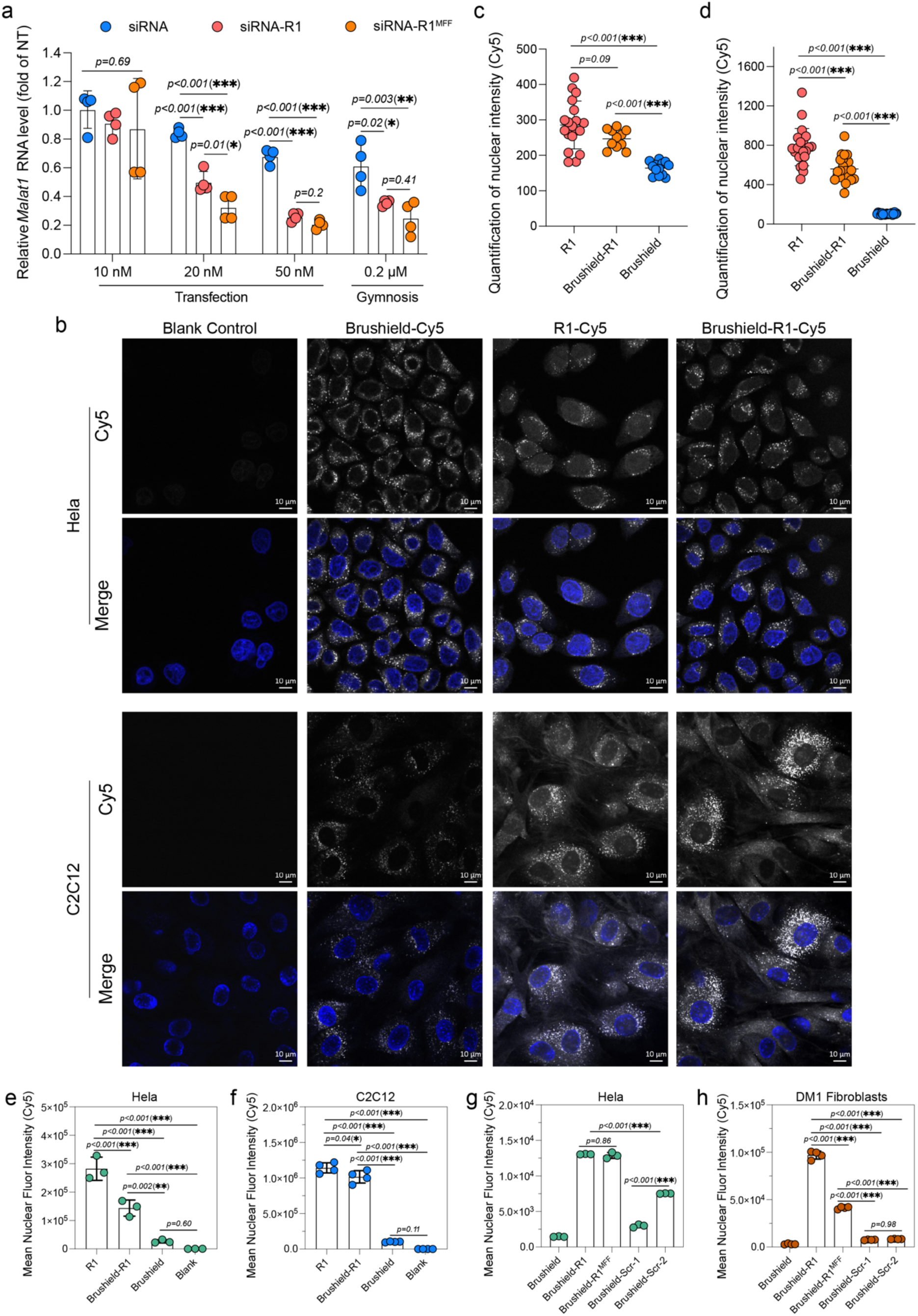
**a**, RT–qPCR analysis of mouse *Malat1* knockdown following 3-day treatment with unconjugated or RNA hexamer motif–conjugated siRNA under transfection-mediated and gymnotic delivery conditions (n = 4 replicates per group). **b–f**, Representative fluorescence images (**b)**, quantification of mean nuclear Cy5 fluorescence intensity (**c** and **d**) and flow cytometric analysis of isolated-nuclei from HeLa (**e**) and C2C12 cells (**f**) treated with R1, Brushield-R1, Brushield only and an untreated control. Scale bars, 10 μm (**b**). **g,h**, Flow cytometric analysis of isolated nuclei evaluating the nuclear accumulation of Brushield-formulated RNA hexamer motifs, including R1, R1^MFF^ and scrambled variants, in epithelial (HeLa cells, **g**) and human DM1 patient-derived fibroblasts (**h**). Data are presented as mean ± s.d. P values were determined by one-way ANOVA followed by Tukey’s post hoc test. *P < 0.05, **P < 0.01, ***P < 0.001.

**Extended Data Figure 5:**
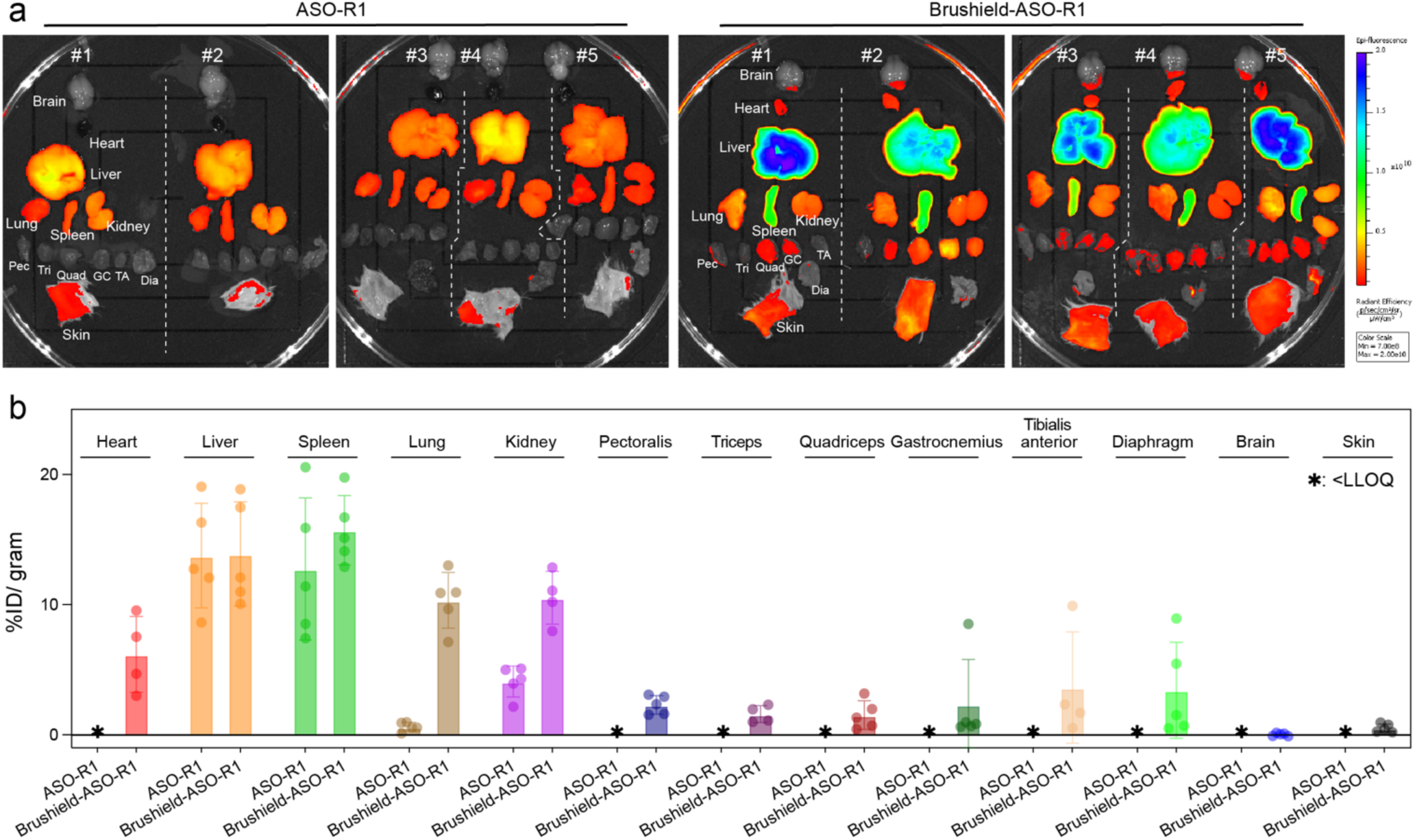
Tissue distribution of free and Brushield-conjugated ASO-R1 following systemic administration. **a,b**, Representative *ex viv*o images (**a**) and corresponding quantification (**b**) showing the distribution of Brushield-ASO-R1 and ASO-R1 across various mouse tissues and major organs at 2 weeks following intravenous tail-vein injection. Data are presented as mean ± s.d. (n = 5 mice per group). * indicates values below the lower limit of quantification (LLOQ).

**Extended Data Figure 6:**
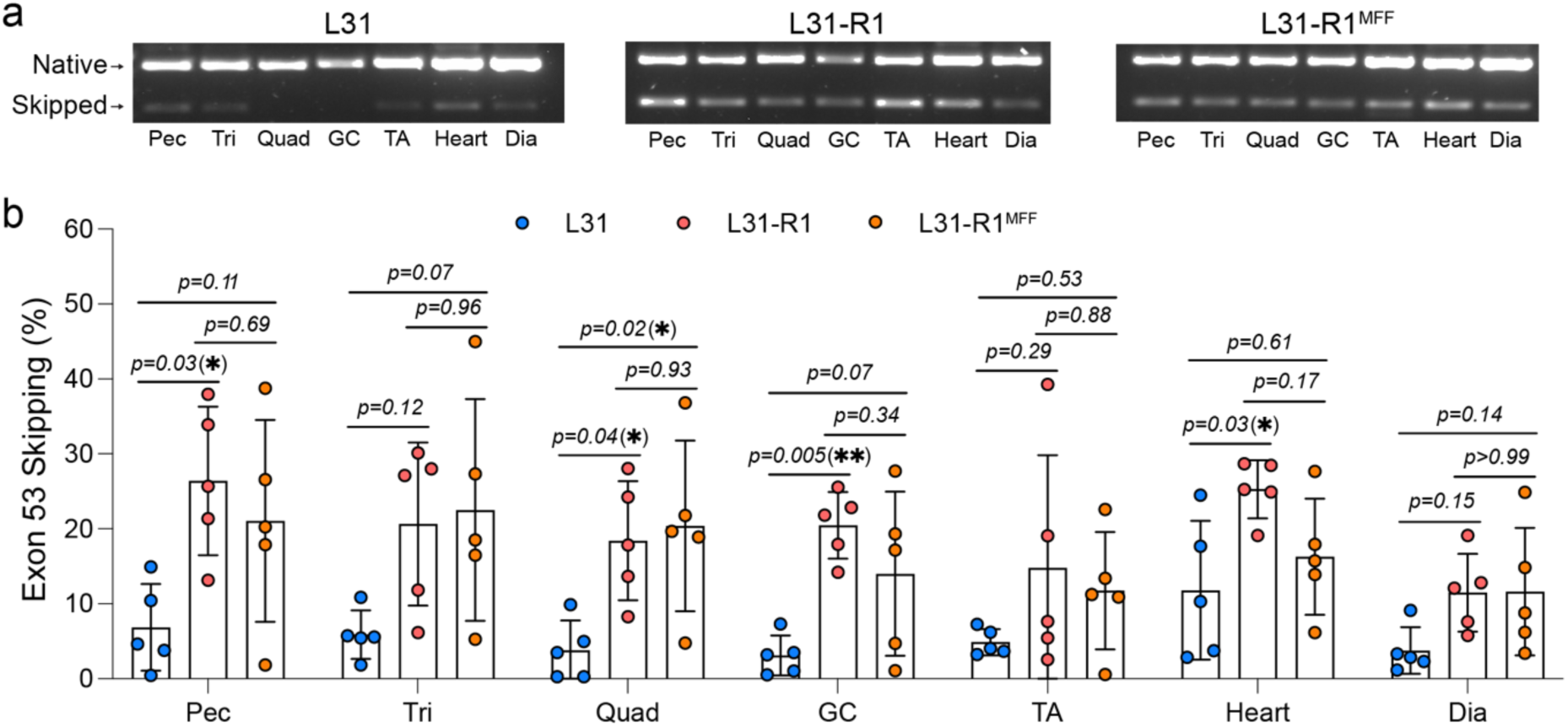
**a**, Representative RT-PCR images showing *Dmd* exon 53-skipping following treatment with indicated ASO formulations. Full-length and exon 53-skipped PCR products are indicated. **b**, Semiquantitative exon 53-skipping efficiency in representative muscle tissues at 2 weeks following systemic administration of free ASOs with or without R1 or R1^MFF^. (n = 5 mice per group). Data are presented as mean ± s.e.m. P values were determined by one-way ANOVA followed by Tukey’s post hoc test. *P < 0.05, **P < 0.01, ***P < 0.001.

**Extended Data Figure 7:**
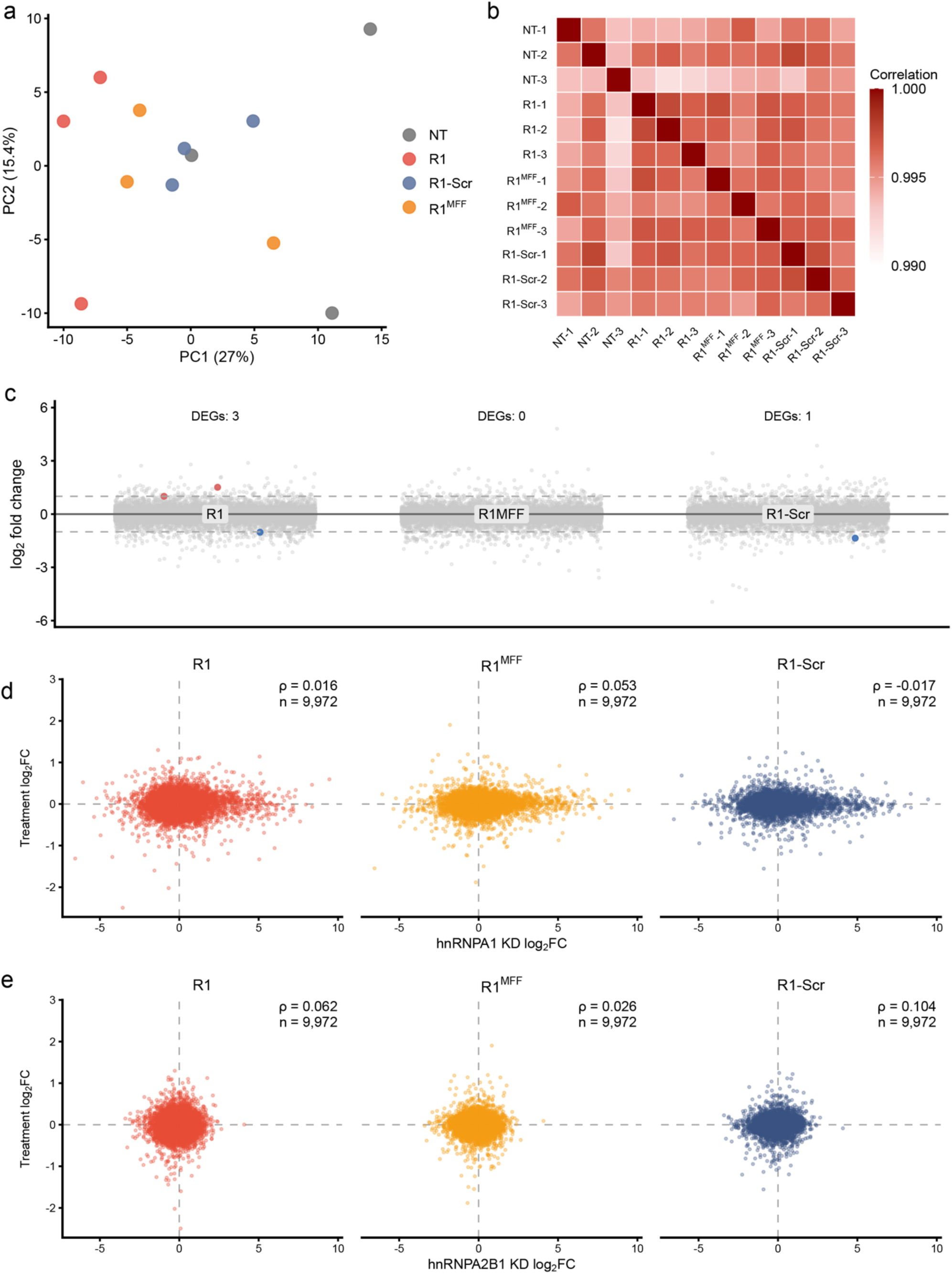
Transcriptome-wide gene expression analysis following R1 and R1^MFF^ treatment. **a**, Principal component analysis (PCA) of RNA-seq profiles from HeLa cells treated with R1, R1^MFF^ or R1-Scr, or left untreated (NT), with three biological replicates per condition. **b**, Pairwise correlation matrix of gene expression profiles across all 12 samples. **c**, Distribution of gene expression log₂ fold changes following treatment relative to NT. Colored dots indicate differentially expressed genes meeting both statistical significance (FDR < 0.05) and fold-change (|log₂FC| > 1) criteria. Dashed lines indicate the twofold-change thresholds. **d,e**, Correlation of treatment-induced gene expression changes with those associated with hnRNPA1 (**d**) or hnRNPA2B1 (**e**) knockdown (KD) in published HeLa RNA-seq datasets. Each dot represents one gene (n = 9,972 shared genes). Spearman’s rank correlation coefficients (ρ) are indicated in each panel.

**Extended Data Figure 8:**
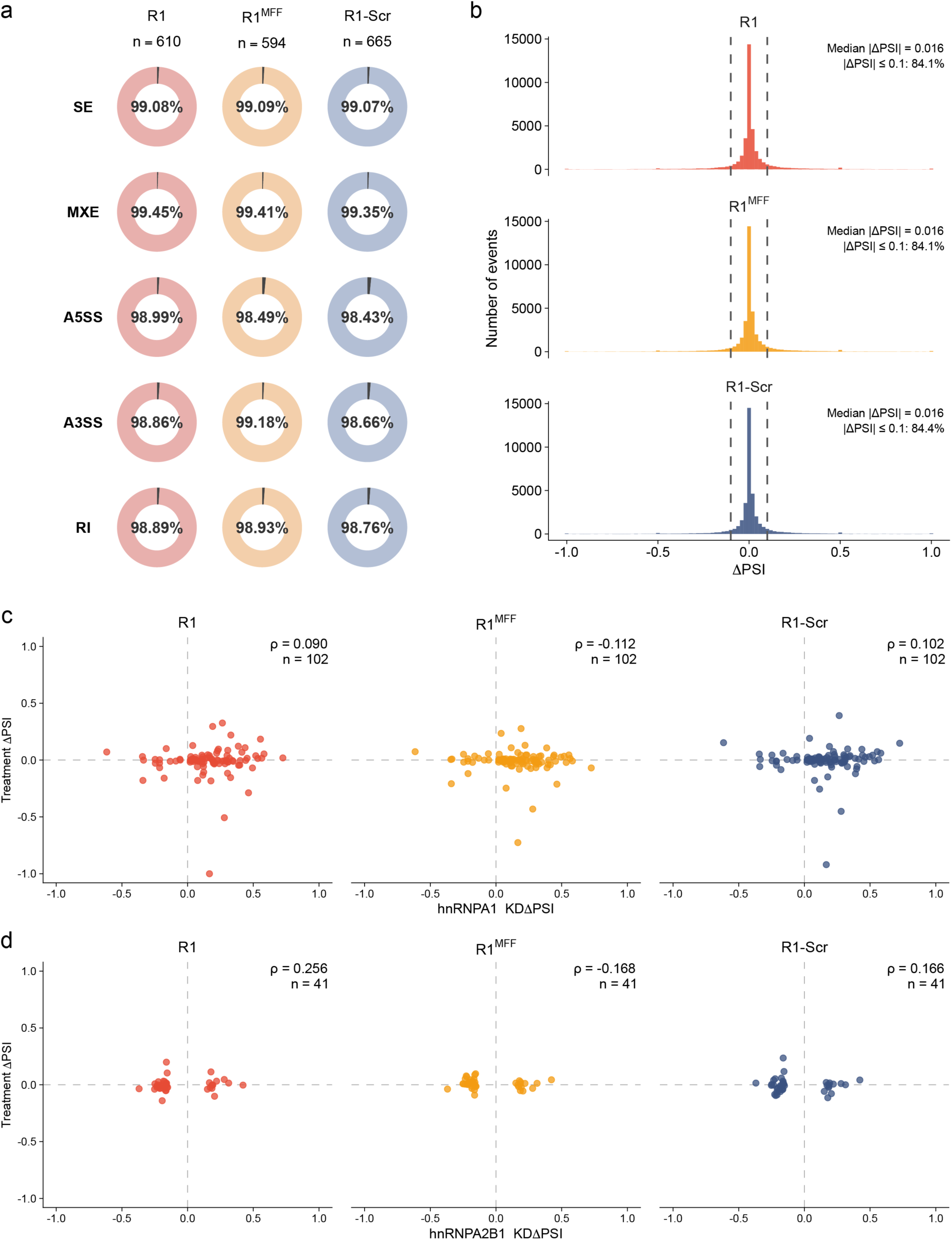
Transcriptome-wide alternative splicing analysis following R1 and R1^MFF^ treatment. a, Proportions of statistically significant (FDR < 0.05) and non-significant alternative splicing events following treatment relative to NT, classified as skipped exons (SE), mutually exclusive exons (MXE), alternative 5′ splice sites (A5SS), alternative 3′ splice sites (A3SS) and retained introns (RI). Percentages within the donut charts indicate the proportions of non-significant events, and numbers below the treatment labels indicate the total numbers of significant splicing events across all five categories. b, Distributions of changes in percent spliced in (ΔPSI) across 35,932 skipped-exon events shared among the three treatment-versus-NT comparisons. Dashed lines indicate ΔPSI = ±0.1. Median absolute ΔPSI values and percentages of events with |ΔPSI| ≤ 0.1 are indicated. c,d, Correlation of treatment-induced changes in exon inclusion with those associated with hnRNPA1 (c, n = 102) or hnRNPA2B1 (d, n = 41) knockdown in published datasets. For exons with multiple matched splicing contexts, the median signed ΔPSI was used for each treatment. Each dot represents an exon. Spearman’s rank correlation coefficients (ρ) and the numbers of matched exons are indicated in each panel.

**Extended Data Figure 9:**
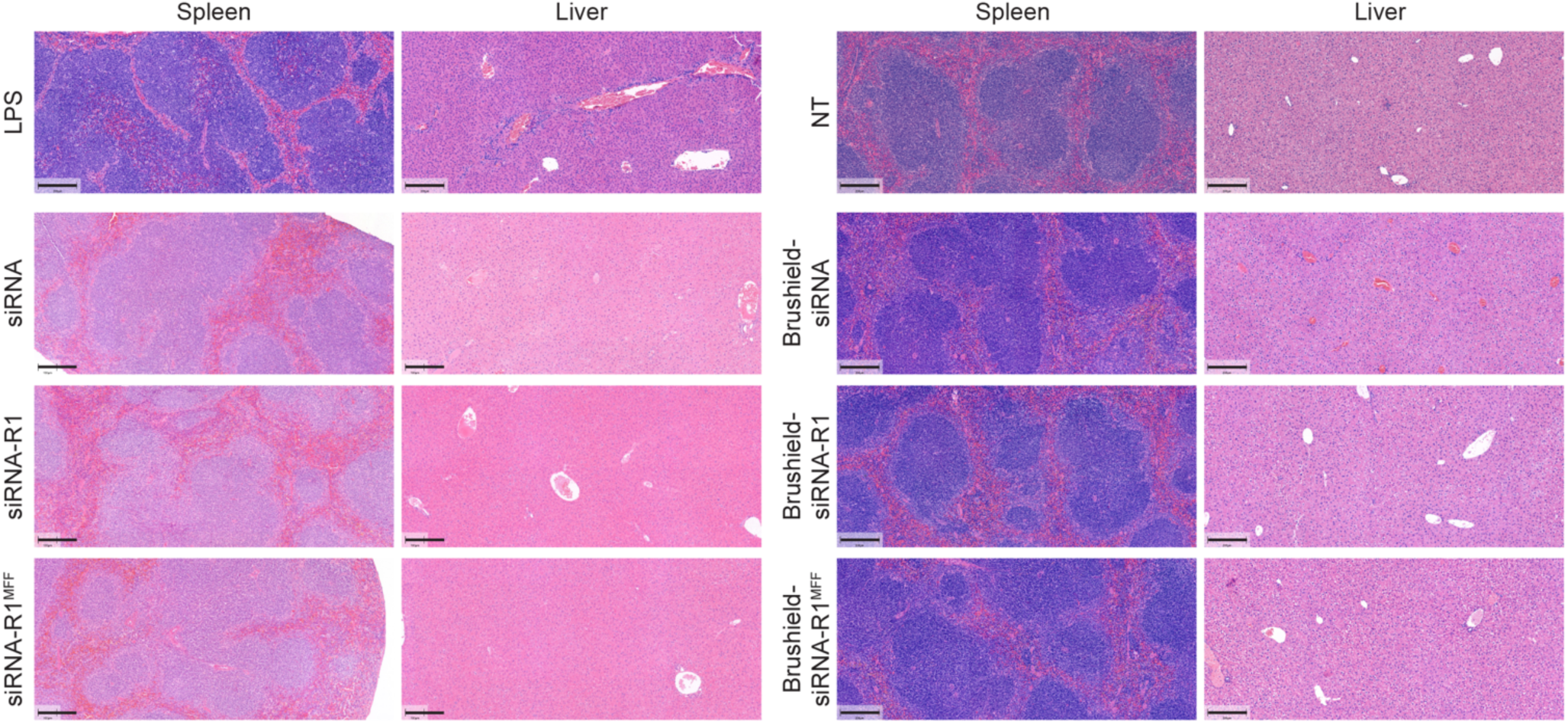
Representative hematoxylin and eosin (H&E)-stained images of liver and spleen sections following systemic administration of free and Brushield-conjugated oligonucleotide formulations, with lipopolysaccharide (LPS) treatment included as an inflammatory positive control. Scale bars, 200 μm.

**Extended Data Figure 10:**
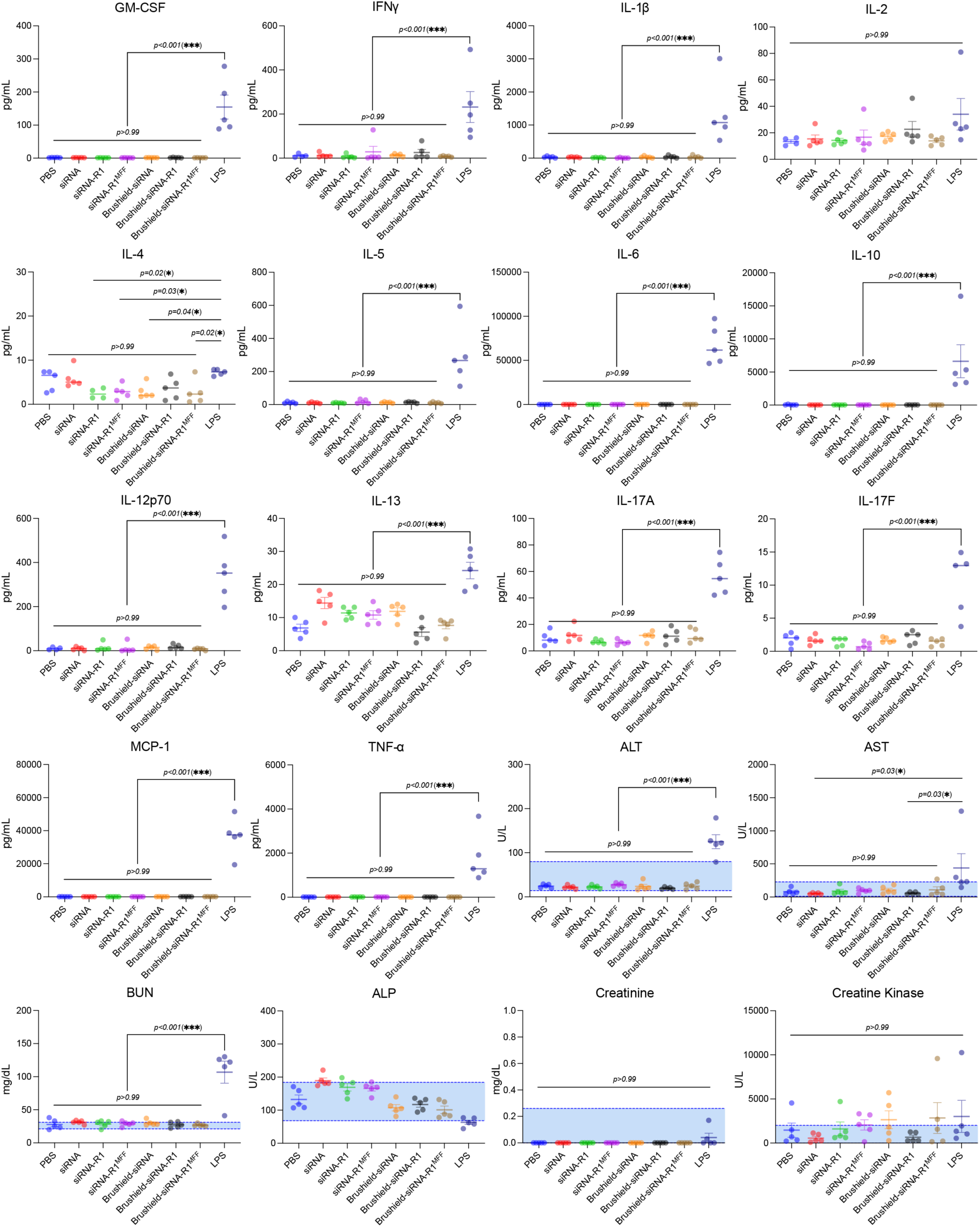
Serum cytokine and chemokine profiles and biochemical markers of liver and kidney function in the C57BL/6 mice following treatment with free and Brushield-conjugated Malat1-targeting siRNA. (n = 5 replicates per group) Data are presented as mean ± s.e.m. P values were determined by one-way ANOVA followed by Tukey’s post hoc test. *P < 0.05, **P < 0.01, ***P < 0.001.

